# Independent evolutionary origins and functional specialization of animal mitofusins

**DOI:** 10.64898/2026.12.04.771411

**Authors:** Hayden Holmlund, Rafael Sênos Demarco, D. Leanne Jones

## Abstract

Mitochondrial remodeling supports cellular differentiation, but how conserved fusion machinery acquires specialized developmental functions remains unclear. For example, during *Drosophila* sperm differentiation, the male germline-specific mitofusin Fuzzy onions (Fzo) drives nebenkern formation through extensive mitochondrial fusion. Here, we combined comparative analyses across 143 animal species with genetic tools to investigate mitofusin specialization. Vertebrate MFN1 and MFN2 arose through early vertebrate whole-genome duplications, whereas drosophilid Fzo likely arose through retrotransposition from an ancestral Marf transcript. Despite sequence divergence and relaxed selection relative to Marf, Fzo retained the predicted mitofusin structure and mitochondrial localization. Ectopic Fzo suppressed early germ-cell loss following Marf depletion, whereas overexpression of human MFN1 (hMFN1), hMFN2, or Marf failed to restore normal nebenkern morphology following Fzo depletion. Furthermore, pathogenic CMT2A mutations engineered into Marf that are sufficient to drive hyperfusion in neurons could not suppress *fzo* depletion phenotypes. Together, these findings reveal how conserved protein architecture can support divergent and unique roles in development.

**Summary:** Independent duplications expanded mitofusin repertoires across animals, while the *Drosophila* paralog Fuzzy onions (Fzo) appears to have emerged from retrotransposition. Genetic tests revealed that Fzo is unique amongst animal mitofusins in the ability to direct nebenkern formation.

## INTRODUCTION

Mitochondria exhibit striking diversity in shape and architecture across eukaryotes, reflecting physiological, developmental, and metabolic demands across cell types, tissues, and species (reviewed by Giacomello et al., 2020; Preminger and Schuldiner, 2024). Despite this diversity, mitochondrial outer-membrane fusion is mediated throughout animals by a conserved family of dynamin-related GTPases known as mitofusins (Varuzhanyan et al., 2019). Mitofusins have been studied extensively in the contexts of mitochondrial dynamics and human disease (reviewed by Tábara et al., 2025), yet the evolutionary origins of their paralog lineages and the relationship between sequence divergence and functional conservation remain opaque and confusing.

Gene duplication provides opportunities for diversification in protein activity and gene expression (Long and Thornton, 2001). Following duplication, ancestral functions may be partitioned between gene copies, or one copy may acquire a new function while the other retains ancestral activity (Force et al., 1999; Innan and Kondrashov, 2010; Lynch and Force, 2000). Duplicates may also retain overlapping biochemical activities while diverging in their expression patterns. New paralogs can arise through whole-genome duplication (Blanc and Wolfe, 2004; Wolfe and Shields, 1997), tandem duplication (Zhang et al., 1998), segmental duplication (Bailey et al., 2002; Cheung et al., 2003), and retrotransposition (Betrán et al., 2002), each potentially leaving genomic signatures that help reconstruct evolutionary history. The mitofusin family provides an opportunity to examine these processes because distinct animal lineages contain paralogs with different cellular roles. Vertebrates possess MFN1 and MFN2, which retain overlapping fusion activities but differ in their biochemical properties and additional cellular functions (Chen et al., 2003; Eura et al., 2003). Likewise, drosophilids possess the broadly expressed mitofusin Marf and the male germline-specific paralog Fuzzy onions (Fzo), which mediates extensive mitochondrial fusion required for spermatid development (Hales and Fuller, 1997; Hwa et al., 2002). These differences raise two related questions: how did the paralogs arise and to what extent do they retain overlapping or specialized functions?

The historical naming of mitofusins can complicate interpretation of evolutionary relationships and biological roles. *Drosophila* Fzo was the first protein identified as a mediator of mitochondrial fusion (Hales and Fuller, 1997), and the name was subsequently adopted for homologs in other organisms, including yeast Fzo1 and nematode FZO-1 (Hermann et al., 1998; Rolland et al., 2009). Similarly, an RNAi-based male-sterility study designated the *Aedes aegypti* mitofusin gene AAEL004471 as *fzo* and reported testis-specific expression (Whyard et al., 2015). However, a later mosquito transcriptomic study annotated the same gene as the transmembrane GTPase Marf (Pinch et al., 2023), and an independent study detected its expression in adult female thoraces (Gonçalves et al., 2009). Together, these reports show that gene names alone cannot establish whether a mitofusin is orthologous to drosophilid Fzo or Marf, or whether its expression is tissue restricted; resolving those questions requires phylogenetic and expression analyses.

Vertebrate MFN1 and MFN2 are generally thought to have arisen during the early vertebrate whole-genome duplications (Santel and Fuller, 2001; Simakov et al., 2020). However, the genomic origin of drosophilid *fzo* remains uncertain, and the extensive sequence divergence of Fzo from Marf complicates comparisons between the proteins. Examining the vertebrate and drosophilid paralogs within a broadly sampled animal phylogeny, together with gene structure and genomic context, can determine independent origins and subsequent patterns of duplicate retention. In addition, sequence and structural comparisons provide complementary strategies to assess which molecular features divergent paralogs retain. Protein structure prediction allows comparison of Fzo with other mitofusins, even where sequence similarity is limited (Jumper et al., 2021). Because three-dimensional structure is generally more conserved than amino-acid sequence (Chothia and Lesk, 1986; Illergård et al., 2009), predicted structures can reveal shared architecture that is difficult to recognize from sequence alone. Genetic tests can then determine whether this molecular conservation is accompanied by retained capacity to support mitofusin-dependent biological processes.

Here, we combined phylogenetics, comparative genomics, structural modeling, molecular-evolutionary analyses, and genetic tests to examine mitofusin diversification across animals. We find that vertebrate MFN1/MFN2 and drosophilid Marf/Fzo arose through independent duplications: successive whole-genome duplications shaped vertebrate mitofusin repertoires, whereas genomic evidence supports a retrotransposition origin for drosophilid *fzo*. Selection analyses revealed contrasting selective intensities among descendant paralog lineages. Finally, we show that Fzo expression restored early germ-cell maintenance following *Marf* depletion, while hMFN1, hMFN2, and Marf failed to restore nebenkern formation and only partially rescued male fertility following *fzo* depletion. Together, these findings link independent mitofusin duplications to divergent cellular roles and reveal asymmetric functional overlap between vertebrate MFNs, Marf and Fzo.

## RESULTS

### Independent gene duplications repeatedly expanded mitofusin repertoires across animals

Mitofusins mediate mitochondrial outer-membrane fusion and contribute to the diverse mitochondrial architectures found across eukaryotic cells (Fig. 1A–B). Most sampled nonvertebrate metazoans had one identified mitofusin, whereas jawed vertebrates possessed the paralogs MFN1 and MFN2, teleost fishes exhibited an additional expansion of the MFN1 family, and drosophilids contained the divergent paralogs Marf and Fzo (Fig. 1C). This distribution suggested that mitofusin repertoires expanded through independent gene-duplication events. To reconstruct these events, we assembled a dataset of 260 mitofusin-family proteins from 150 species—143 metazoans and seven fungal outgroups—and mapped copy number and paralog identity onto a simplified species phylogeny (Fig. 2A).

**Figure 1.**
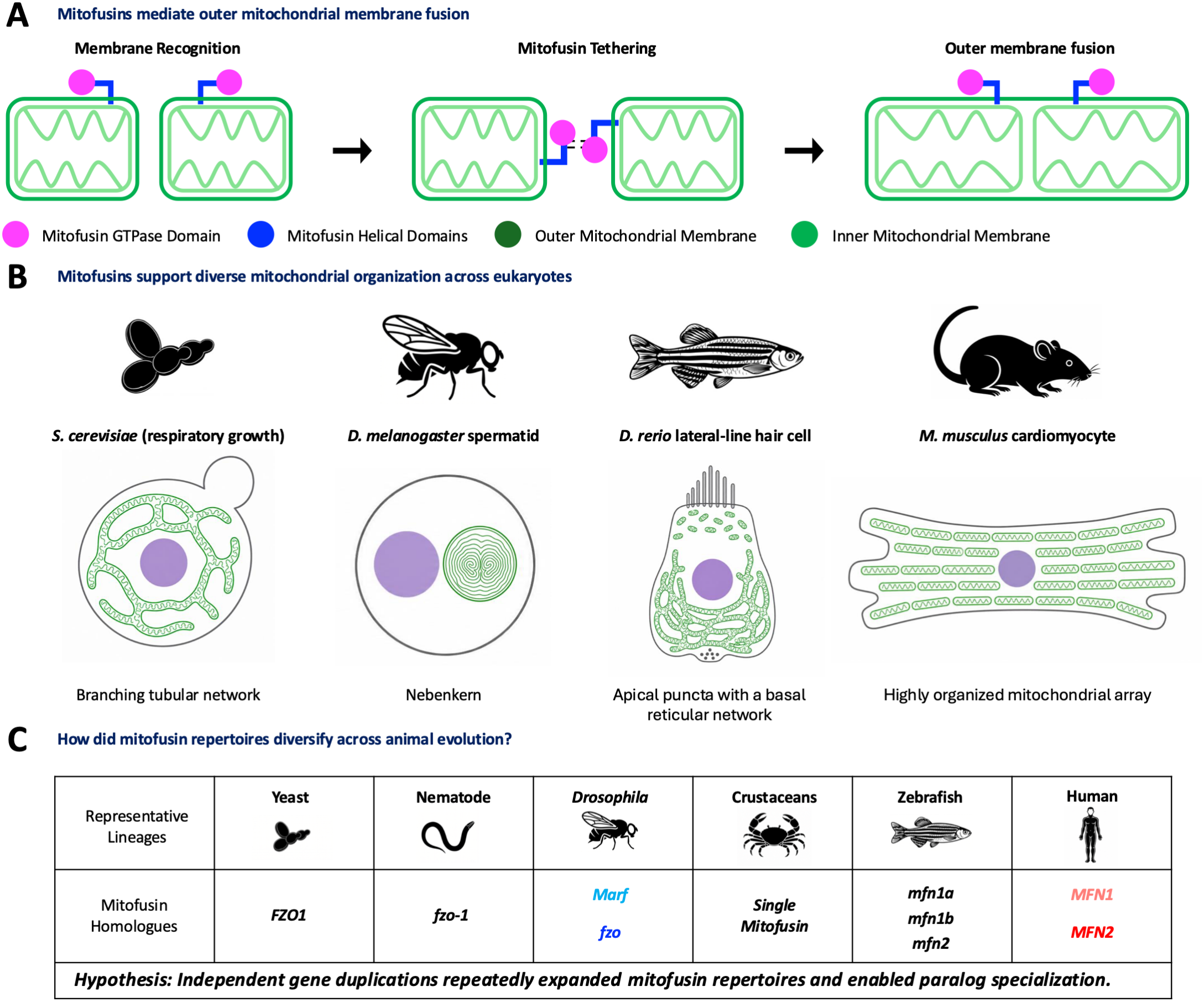
Mitofusins mediate mitochondrial outer-membrane fusion across diverse cellular contexts. **(A)** Simplified schematic of mitofusin-mediated outer mitochondrial membrane fusion. Mitofusins are anchored in the outer mitochondrial membrane by a C-terminal transmembrane region, with their N-terminal GTPase and associated helical regions exposed to the cytosol. Interactions between mitofusins on opposing mitochondria promote membrane recognition and tethering. GTP binding and hydrolysis drive conformational changes that bring the opposing membranes into proximity and promote their fusion. Inner mitochondrial membrane fusion is not depicted. **(B)** Representative mitochondrial organizations found in different organisms and cell types. *Saccharomyces cerevisiae* cells undergoing respiratory growth contain interconnected, branching tubular mitochondrial networks. During *Drosophila melanogaster* spermatogenesis, mitochondria aggregate and fuse following meiosis to form the giant spherical nebenkern, whose paired mitochondrial derivatives produce a characteristic onion-like appearance in cross-section. Zebrafish (*Danio rerio*) lateral-line hair cells exhibit polarized mitochondrial organization, with small mitochondria concentrated at the apical pole and a large reticular mitochondrial network at the basal pole near the synaptic ribbons. Mouse (*Mus musculus*) cardiomyocytes contain densely packed, highly ordered mitochondrial arrays aligned with the contractile apparatus. These examples illustrate how mitochondrial fusion contributes to diverse forms of mitochondrial organization but do not imply that differences in mitofusin copy number alone generate this morphological diversity. **(C)** Conceptual framework motivating this study. Most sampled animal lineages retain a single ancestral mitofusin, whereas independent gene duplications expanded the mitofusin repertoire in vertebrates, teleost fishes, and drosophilids. We investigated how independent gene duplications shaped mitofusin repertoires and subsequent paralog divergence. Representative mitofusin gene names are shown; “single mitofusin” denotes lineages in which only one ancestral homolog was identified. A consistent color scheme is used throughout the manuscript: drosophilid Marf, light blue; drosophilid Fzo, dark blue; vertebrate MFN1, light red; and vertebrate MFN2, dark red.

**Figure 2.**
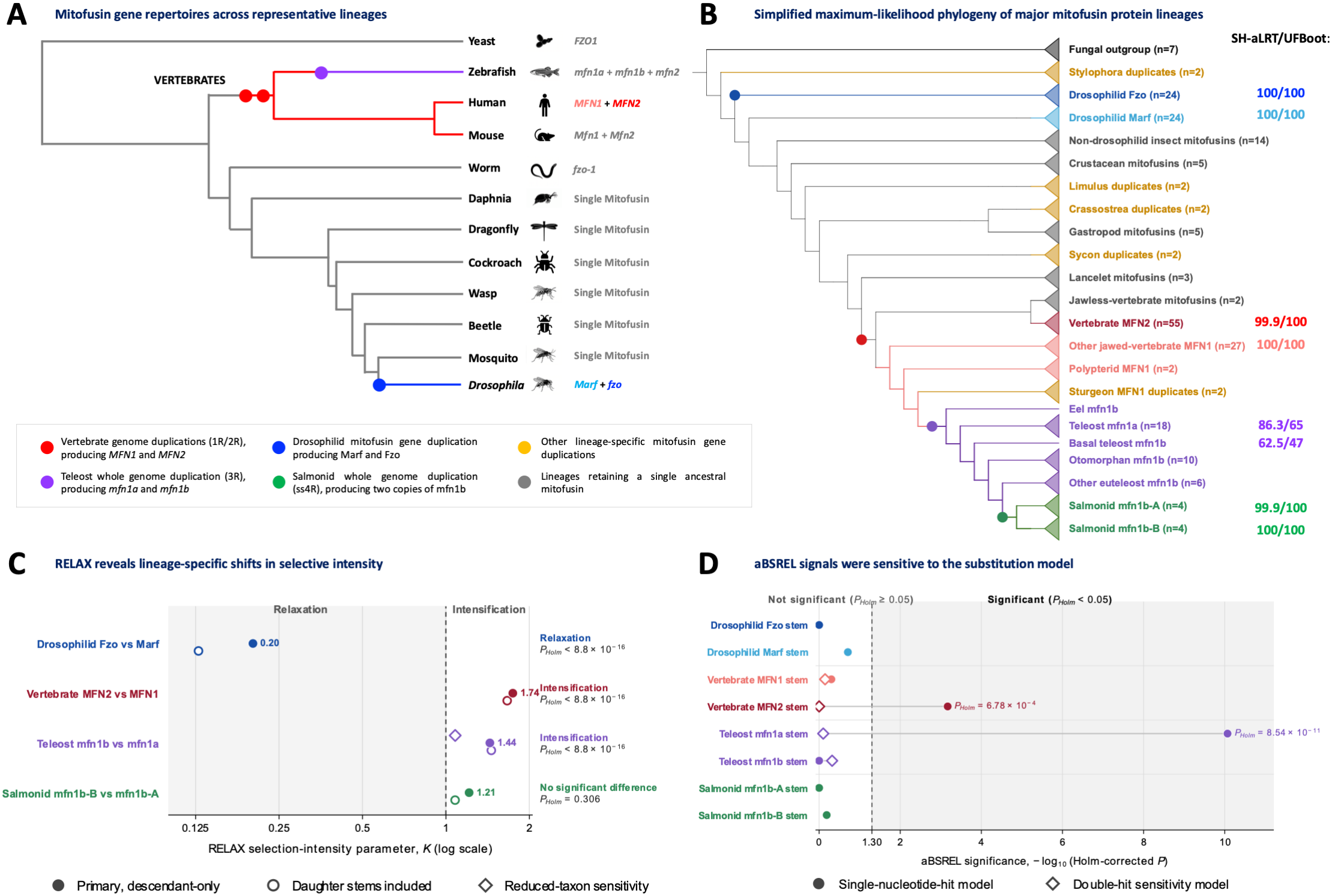
Repeated gene duplications shaped mitofusin repertoires across Metazoa. **(A)** Distribution of recognized mitofusin gene families across representative eukaryotic lineages, shown on a simplified species phylogeny. Colored circles indicate inferred duplication events: the early vertebrate whole-genome duplications (1R/2R), which produced MFN1 and MFN2; the teleost-specific whole-genome duplication (3R), which produced mfn1a and mfn1b; the salmonid-specific whole-genome duplication (ss4R), which produced two mfn1b lineages; and the drosophilid mitofusin duplication, which produced Marf and Fzo. Gold indicates additional lineage-specific mitofusin duplications, and gray indicates lineages retaining a single ancestral mitofusin. The topology and lineage selection are schematic and are not drawn to scale. **(B)** Simplified maximum-likelihood phylogeny of major mitofusin protein lineages. The phylogeny was inferred from a curated alignment of 260 proteins representing 143 metazoan species and seven fungal outgroup species. Major clades were collapsed for display; numbers in parentheses indicate the number of sequences represented by each collapsed clade. Selected node-support values are shown as SH-like approximate likelihood-ratio test/ultrafast-bootstrap percentages. The complete, expanded phylogeny is provided in Supplementary Figure S1. Colored circles identify the focal duplication events defined in panel A. **(C)** RELAX tests of changes in selective intensity between paralog lineages. Values of the selection-intensity parameter, *K*, below 1 indicate relaxation in the named test lineage relative to the reference lineage, whereas values above 1 indicate intensification. Filled circles show the primary descendant-only analyses, open circles show sensitivity analyses in which the two immediate postduplication daughter stems were included in their respective branch sets, and the open diamond shows the reduced-taxon teleost sensitivity analysis. Holm-adjusted *P*-values are shown at right. **(D)** aBSREL tests for episodic diversifying selection on the two daughter stems following each focal duplication. The horizontal axis shows −log₁₀-transformed Holm-adjusted *P*-values; the dashed line at 1.30 denotes the significance threshold for Holm-adjusted P values of *P* = 0.05. Filled circles represent the single-nucleotide-hit model, and open diamonds represent sensitivity analyses permitting double-nucleotide substitutions. Initial signals on the vertebrate MFN2 and teleost mfn1a stems were no longer significant when double-nucleotide substitutions were permitted. Branch and lineage colors are consistent across panels.

Maximum-likelihood phylogenetic analysis recovered distinct clades corresponding to vertebrate MFN1, vertebrate MFN2, drosophilid Marf, and drosophilid Fzo, with SH-aLRT/ultrafast-bootstrap support of 100/100, 99.9/100, 100/100, and 100/100, respectively (Fig. 2B; Supplementary Fig. S1). Within teleost fishes, MFN1-family sequences segregated into Mfn1a and Mfn1b lineages, consistent with their origin during the teleost-specific whole-genome duplication. Support at the basal Mfn1a and Mfn1b nodes was limited (86.3/65 and 62.5/47, respectively), but the distribution of both paralogs across teleosts is consistent with their presence in the common ancestor of the sampled lineages. A subsequent salmonid-specific expansion of Mfn1b produced two strongly supported paralog groups, which we designated Mfn1b-A and Mfn1b-B for clarity (100/100 and 99.9/100, respectively). Additional expansions were recovered in cyprinids, sturgeon, and *Xenopus*, consistent with the lineage-specific whole-genome duplications documented in these groups.

Candidate lineage-specific duplications were also identified in the eastern oyster *Crassostrea virginica*, the horseshoe crab *Limulus polyphemus*, the coral *Stylophora pistillata*, and the sponge *Sycon ciliatum* (Fig. 2B; Supplementary Fig. S1). However, corresponding duplicates were not recovered from the closely related species examined, leaving uncertain whether these sequences represent *bona fide* recent duplications, ancient duplicates retained in only a narrow subset of species, or genome-assembly and annotation artifacts. Thus, mitofusin copy number has changed repeatedly during animal evolution, particularly in association with whole-genome duplication, although only one mitofusin was identified in most sampled nonvertebrate lineages.

Both Marf and Fzo homologs were recovered in 24 *Drosophila* species, and each paralog formed a strongly supported monophyletic clade (Fig. 2B; Supplementary Fig. S1). By contrast, all sampled non-drosophilid insects had one identified mitofusin, supporting a Marf–Fzo duplication before the diversification of the sampled *Drosophila* species, most likely after divergence from the sampled non-drosophilid dipterans. The *Aedes aegypti* locus AAEL004471, previously designated *fzo* in a mosquito male-sterility study, instead corresponds to the ancestral Marf lineage. Nematode FZO-1 homologs grouped with other single-copy metazoan mitofusins rather than with drosophilid Fzo, showing that the shared name does not indicate one-to-one orthology. Whereas the vertebrate MFN1/MFN2 and teleost Mfn1a/Mfn1b expansions correspond to established whole-genome duplications, the Marf–Fzo duplication has no recognized association with such an event. Rather, the restricted distributions of these paralog families support independent origins. We next tested whether the divergence of Marf–Fzo was accompanied by changes in selective intensity.

### Mitofusin paralogs differ in selective intensity

We used RELAX to test whether selective intensity differed between descendant paralog lineages from four focal duplications (Fig. 2C; Supplementary Table S2). RELAX estimates a selection-intensity parameter, *K*, with values below 1 indicating relaxation, while values above 1 indicate intensification in the test lineage relative to the reference lineage. Vertebrate MFN2 showed higher selective intensity relative to MFN1 (*K* = 1.74; likelihood-ratio test (LRT) = 253.60; Holm-adjusted *P* < 8.8 × 10⁻¹⁶) (Fig. 2C; Supplementary Table S2). The estimate remained similar when the immediate postduplication MFN1 and MFN2 daughter stems were included (*K* = 1.66). Teleost Mfn1b likewise showed higher selective intensity relative to Mfn1a (*K*= 1.44; LRT = 72.35; Holm-adjusted *P* < 8.8 × 10⁻¹⁶), with a similar estimate after including the daughter stems (*K* = 1.46) (Fig. 2C; Supplementary Table S2). Excluding matched stickleback and Asian arowana paralogs reduced the estimate to *K* = 1.08, indicating sensitivity to taxon composition. By contrast, salmonid Mfn1b-B did not differ significantly in selective intensity from Mfn1b-A (*K* = 1.21; LRT = 1.05; Holm-adjusted *P* = 0.306) (Fig. 2C; Supplementary Table S2). In drosophilids, Fzo showed marked relaxation of selection relative to Marf (*K* = 0.20; likelihood-ratio test [LRT] = 1,587.12; Holm-adjusted *P* < 8.8 × 10⁻¹⁶) (Fig. 2C; Supplementary Table S2). Including the immediate postduplication Marf and Fzo daughter stems yielded the same conclusion (*K* = 0.13), supporting the robustness of the relaxation signal to branch-set definition.

We next used aBSREL to test the two immediate daughter stems arising from each focal duplication for episodic diversifying selection (Fig. 2D; Supplementary Table S2). All reported aBSREL *P* values were adjusted using the Holm method (Smith et al., 2015). Under the single-hit model, neither the Fzo nor Marf postduplication stem showed significant evidence of episodic diversifying selection (*P* = 1.000 and 0.196, respectively) (Fig. 2D; Supplementary Table S2). Neither salmonid Mfn1b daughter stem was significant (*P* = 1.000 for Mfn1b-A; *P* = 0.651 for Mfn1b-B). The vertebrate MFN2 stem was significant (*P* = 6.78 × 10⁻⁴), whereas the MFN1 stem was not (*P* = 0.500). However, the MFN2 signal was not retained when simultaneous double-nucleotide substitutions were permitted (*P* = 1.000) (Fig. 2D; Supplementary Table S2). The teleost Mfn1a stem likewise produced a significant single-hit signal (*P* = 8.54 × 10⁻¹¹) that was not retained under the double-hit model (*P* = 0.793). The corresponding Mfn1b stem was nonsignificant under both models.

Together, these analyses reveal contrasting evolutionary trajectories following independent mitofusin duplications: Fzo experienced marked relaxation of selection relative to Marf, whereas vertebrate MFN2 showed intensified selection relative to MFN1. These findings suggest that Fzo evolved under reduced selective constraints, potentially facilitating its specialization for spermatogenesis, whereas intensified selection on MFN2 is consistent with the retention of ancestral mitofusin functions. Neither the Fzo nor Marf postduplication stem showed significant evidence of episodic diversifying selection. To place these selective trajectories in their genomic context, we next traced how successive whole-genome duplications shaped mitofusin repertoires across vertebrate lineages.

### Successive whole-genome duplications generated lineage-specific vertebrate mitofusin repertoires

To investigate vertebrate mitofusin evolution, we compared mitofusin loci across lineages affected by successive whole-genome duplications. Across mammals, birds, and non-teleost ray-finned fishes, MFN1 and MFN2 each occupied a conserved genomic neighborhood (Fig. 3A). Maximum-likelihood analysis also recovered distinct MFN1 and MFN2 clades across jawed vertebrates (Supplementary Fig. S1). Together with the established history of vertebrate genome duplication, these observations are consistent with an origin of the two paralog lineages through the early vertebrate whole-genome duplications (1R and 2R), approximately 500 million years ago (Simakov et al., 2020), before the diversification of extant jawed vertebrates, rather than through a more recent, lineage-specific local duplication.

**Figure 3.**
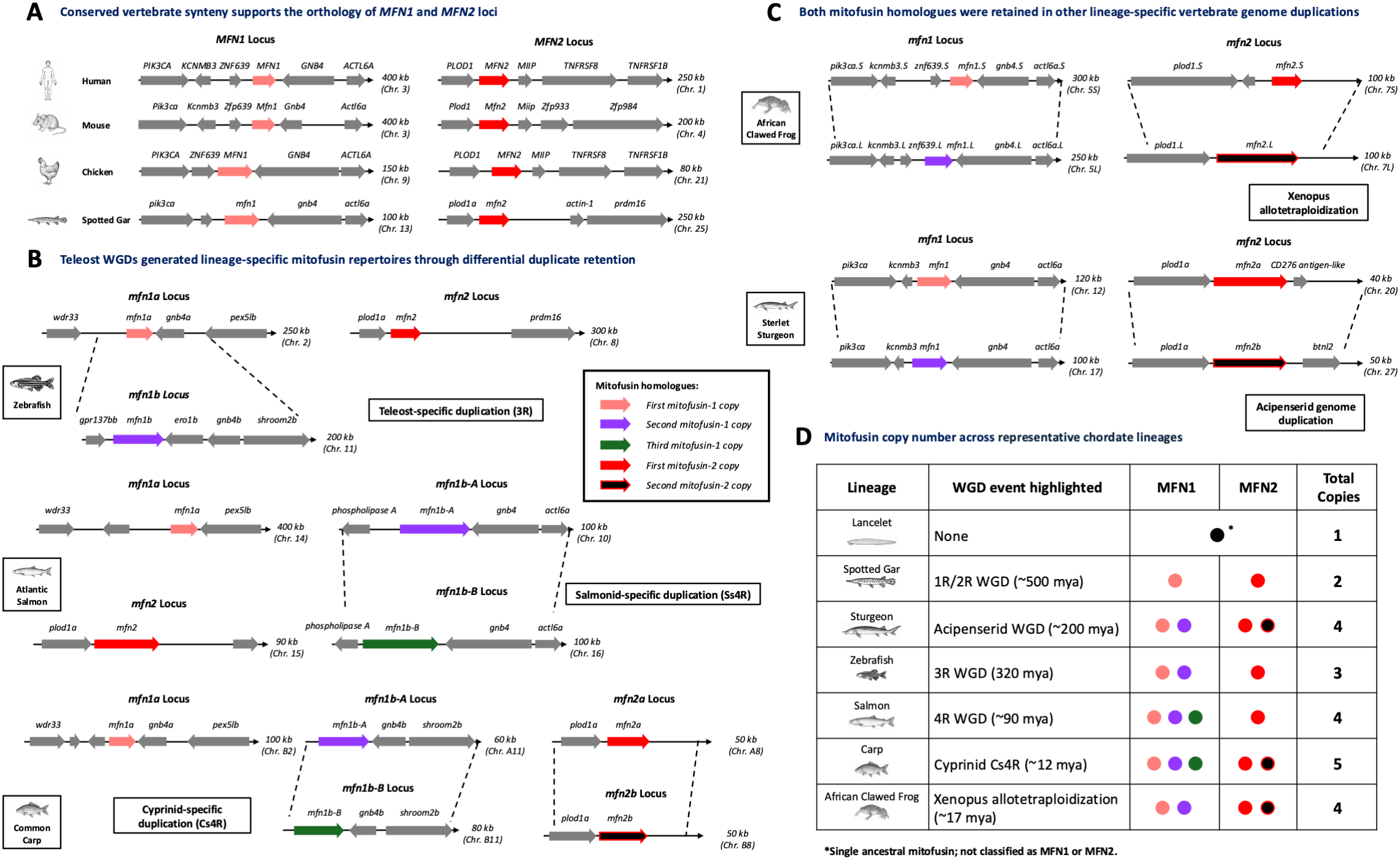
Whole-genome duplications and differential duplicate retention shaped vertebrate mitofusin repertoires. **(A)** Conserved gene neighborhoods surrounding *MFN1* and *MFN2* in representative vertebrates support the orthology and long-term conservation of these loci. Their distinct chromosomal neighborhoods are consistent with an ancient origin of the two vertebrate mitofusin families associated with the 1R/2R whole-genome duplications. **(B)** The teleost-specific whole-genome duplication (3R) was followed by retention of the MFN1-derived *mfn1a* and *mfn1b* loci and a single *mfn2* locus in zebrafish. Following the independent salmonid-specific genome duplication (ss4R), Atlantic salmon retained two *mfn1b* loci (*mfn1b-A* and *mfn1b-B*) alongside *mfn1a* and *mfn2*. Common carp has five illustrated mitofusin loci: *mfn1a* on chromosome B2, *mfn1b*-like loci on chromosomes A11 and B11, and *mfn2*-like loci on chromosomes A8 and B8. The A11/B11 and A8/B8 pairs are consistent with retention of duplicates following the cyprinid-specific genome duplication (Cs4R). The chromosome B2 *mfn1a* locus is included based on its annotation and conserved gene neighborhood; its predicted protein (XP_042575273.1) contains a gap within the conserved GTPase domain and was excluded from the protein alignment and phylogenetic analysis. Thus, five carp genomic loci are illustrated here, whereas four carp proteins are included in the phylogenetic dataset. **(C)** Conserved gene neighborhoods also support the presence of two MFN1-like and two MFN2-like loci in *Xenopus laevis* and sterlet sturgeon, consistent with duplicate retention following their respective lineage-specific genome duplications. **(D)** Mitofusin locus counts across representative chordate lineages. The WGD column highlights the duplication event relevant to each illustrated repertoire; it does not list earlier whole-genome duplications shared with ancestral lineages. The five loci counted for carp include the chromosome B2 *mfn1a* locus described in panel B. Colored circles indicate copies in the MFN1 and MFN2 families; colors distinguish copies within the illustrated lineage and do not imply that similarly colored copies in different lineages arose from the same duplication event. The black circle denotes the single ancestral mitofusin illustrated for lancelet, which is not assigned to MFN1 or MFN2. In the synteny diagrams, colored arrows indicate mitofusin loci, gray arrows indicate neighboring genes, arrowheads indicate transcriptional orientation, and dashed lines connect corresponding genomic neighborhoods. Approximate genomic interval sizes and chromosome assignments are shown beside each region.

The teleost-specific whole-genome duplication (3R) further expanded the family. Zebrafish and other sampled teleosts retained *mfn1a* and *mfn1b* but generally retained only one *mfn2* gene (Fig. 3B). More recent duplications produced different repertoires. Atlantic salmon retained two *mfn1b* loci, corresponding to the Mfn1b-A and Mfn1b-B lineages, alongside *mfn1a* and *mfn2*. Common carp retained one *mfn1a*, two *mfn1b*, and two *mfn2* loci, for a total of five mitofusin genes (Fig. 3B). Only four carp proteins were included in the alignment and phylogenetic analysis because the predicted protein from the chromosome B2 *mfn1a* locus (XP_042575273.1) contains a gap within the conserved GTPase domain. The locations and neighboring genes of these loci are consistent with retention of duplicates following the salmonid and cyprinid genome duplications, respectively.

Additional expansions occurred outside teleosts. The allotetraploid frog *Xenopus laevis* retained two *mfn1* and two *mfn2* loci, whereas the diploid *X. tropicalis* retained one of each (Fig. 3C). Sterlet sturgeon likewise contained four chromosomally anchored mitofusin loci: two *mfn1*-like and two *mfn2*-like loci (Fig. 3C). Their genomic neighborhoods are consistent with retention following the respective lineage-specific genome duplications. Together, these comparisons reveal distinct patterns of duplicate retention after successive vertebrate genome duplications (Fig. 3D). The sampled lineages include the two-gene MFN1/MFN2 complement, the three-gene complement common among teleosts, and larger repertoires in salmonids, cyprinids, sturgeons, and allotetraploid *Xenopus*.

### Comparative genomics supports a retrotransposition origin for drosophilid fzo

Among the mitofusin duplications examined here, the *Marf*–*fzo* duplication was not associated with a recognized whole-genome-duplication event. We therefore compared the species distribution, exon–intron organization, chromosomal locations, and transcript expression patterns of these genes to investigate the origin of *fzo* (Fig. 4; Supplementary Table S3; Supplementary Figure S2A–C). Retrotransposition offers a potential mechanism: reverse transcription and genomic insertion of a processed transcript can produce a duplicate that lacks the introns of its parental gene and occupies a distinct locus.

**Figure 4.**
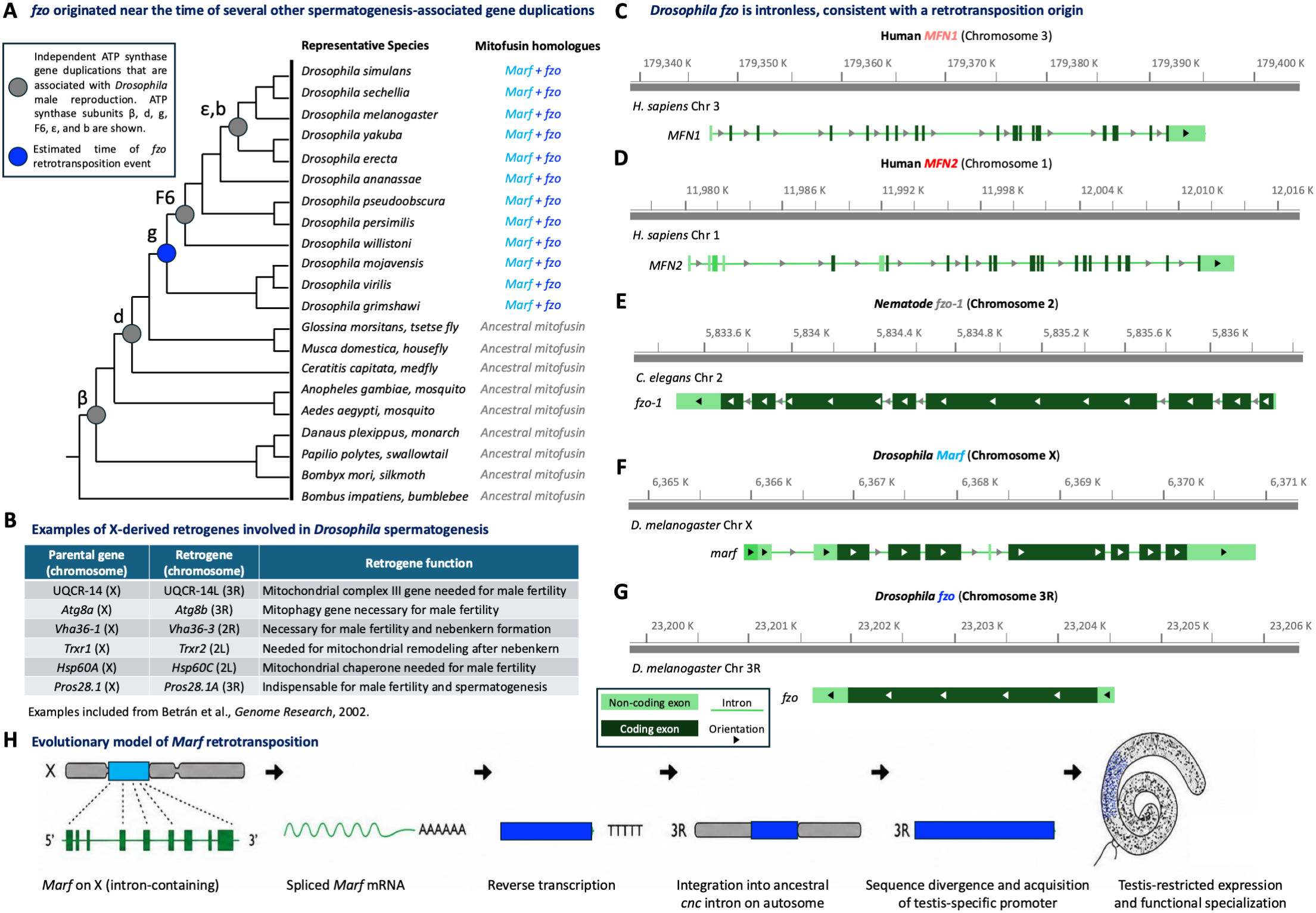
Comparative genomic evidence supports a retrotransposition origin for *Drosophila fzo*. **(A)** Phylogenetic distribution of mitofusin homologues across representative insects. All 24 Drosophila species included in the paired-paralog analysis possess both *Marf* (light blue) and the derived paralog *fzo* (dark blue), whereas the sampled nondrosophilid insects retain a single mitofusin homologue. The dark-blue node marks the inferred interval in which *fzo* originated. Gray nodes indicate previously described duplications of ATP synthase subunit genes associated with male reproduction. **(B)** Examples of previously characterized X-derived autosomal retrogenes associated with male fertility, spermatogenesis, or mitochondrial remodeling in *Drosophila*. These movements provide evolutionary context for the proposed origin of *fzo* and illustrate the “out-of-the-X” pattern described for male germline-expressed genes. **(C–G)** Exon–intron organization of representative mitofusin loci: human *MFN1* **(C)** and *MFN2* **(D)**, *Caenorhabditis elegans fzo-1* **(E)**, *D. melanogaster Marf* **(F)**, and *D. melanogaster fzo* **(G)**. Human *MFN1* and *MFN2*, nematode *fzo-1*, and the X-linked *Drosophila Marf* locus contain multiple coding exons. In contrast, the autosomal *Drosophila fzo* locus on chromosome arm 3R is intronless, as expected for a duplicate generated through reverse transcription of a processed transcript. Coding and noncoding exonic regions are shown in dark and light green, respectively; connecting lines represent introns, and arrowheads indicate transcriptional orientation. **(H)** Proposed model for the origin of *fzo*. A processed transcript derived from the ancestral X-linked *Marf* locus was reverse-transcribed and integrated at an autosomal locus, producing an intronless autosomal retrogene that subsequently diverged, with present-day *fzo* showing testis-enriched expression and a specialized role in spermatogenesis.

Both Marf and a Fzo-family locus were identified in each of the 24 *Drosophila* species included in our comparative analysis (Fig. 4A; Supplementary Table S3). Other sampled insects, including non-*Drosophila* dipterans, generally contained a single identified mitofusin homolog corresponding to the ancestral Marf lineage. This distribution is consistent with the *Marf*–*fzo* duplication occurring on the lineage leading to the sampled *Drosophila* species, before their diversification. The inferred interval broadly overlaps with previously described duplications of ATP synthase genes associated with mitochondrial remodeling during drosophilid spermatogenesis (Sawyer et al., 2017) (Fig. 4A–B).

Exon–intron organization supported the retrotransposition hypothesis. Human *MFN1* and *MFN2*, together with *Caenorhabditis elegans fzo-1*, contain multiple coding exons (Fig. 4C–E). Across the 24 *Drosophila* species examined, the annotated *Marf* transcripts contained 7–9 exons, whereas 23 of the 24 Fzo-family transcripts were annotated as single-exon genes (Supplementary Table S3). The exception, *D. eugracilis*, had two annotated exon features associated with a one-nucleotide sequence correction; this annotation does not establish a spliceosomal intron, and its intron status remains unresolved. Chromosomal assignments showed a similarly consistent distinction: every *Marf* locus assigned to a chromosome or chromosome-specific scaffold mapped to the X chromosome or its XL arm, whereas every comparably assigned Fzo-family locus mapped to an autosome (Supplementary Table S3). In *D. melanogaster*, these loci lie on the X chromosome and autosomal arm 3R, respectively, with *fzo* nested within the fifth intron of *cap-n-collar* (*cnc*), as previously described (Kwon et al., 2009) (Fig. 4F–G).

The expression patterns of *fzo* also resemble those of previously described testis-biased retrogenes (Betrán et al., 2002). Public transcriptomic data showed pronounced male-biased *fzo* expression across eight sampled drosophilid species (Chen et al., 2014) (Supplementary Fig. S2A), indicating that its gonadal expression pattern extends beyond *D. melanogaster*. In *D. melanogaster*, tissue-level data showed strong *fzo* enrichment in testes relative to other tissues (Leader et al., 2018) (Supplementary Fig. S2B), consistent with earlier studies documenting male germline-restricted *fzo* transcription and developmentally regulated accumulation of Fzo protein during spermatogenesis (Hales and Fuller, 1997; Hwa et al., 2002). Single-nucleus transcriptomic data further revealed distinct expression patterns within the testis, with prominent *fzo* signal in populations annotated as mid and late spermatocytes, where *Marf* signal appeared comparatively sparse (David et al., 2020; Leader et al., 2018; Li et al., 2022) (Supplementary Fig. S2C). These patterns suggest developmental differences in paralog expression and raise the possibility that limited *Marf* expression during spermatocyte development contributes to the male sterility caused by *fzo* loss (Hales and Fuller, 1997; Hwa et al., 2002). Taken together, the phylogenetic distribution, gene-structure contrast, and chromosomal positions support a retrotransposition origin for drosophilid *fzo* (Betrán et al., 2002) (Fig. 4H).

### Fzo retains conserved mitofusin architecture despite extensive sequence divergence

Fzo provides an experimentally tractable example of specialization following mitofusin duplication. Its role in nebenkern formation involves one of the most extensive mitochondrial fusion events described in animals (Hales and Fuller, 1997; Vedelek et al., 2024), yet Fzo shares less than 40% pairwise amino-acid identity with Marf and the human mitofusins (Fig. 5A–B). Therefore, we compared domain organization, functionally important sequence positions, and predicted three-dimensional structure to determine whether Fzo retained the defining molecular features of the family (Fig. 5).

**Figure 5.**
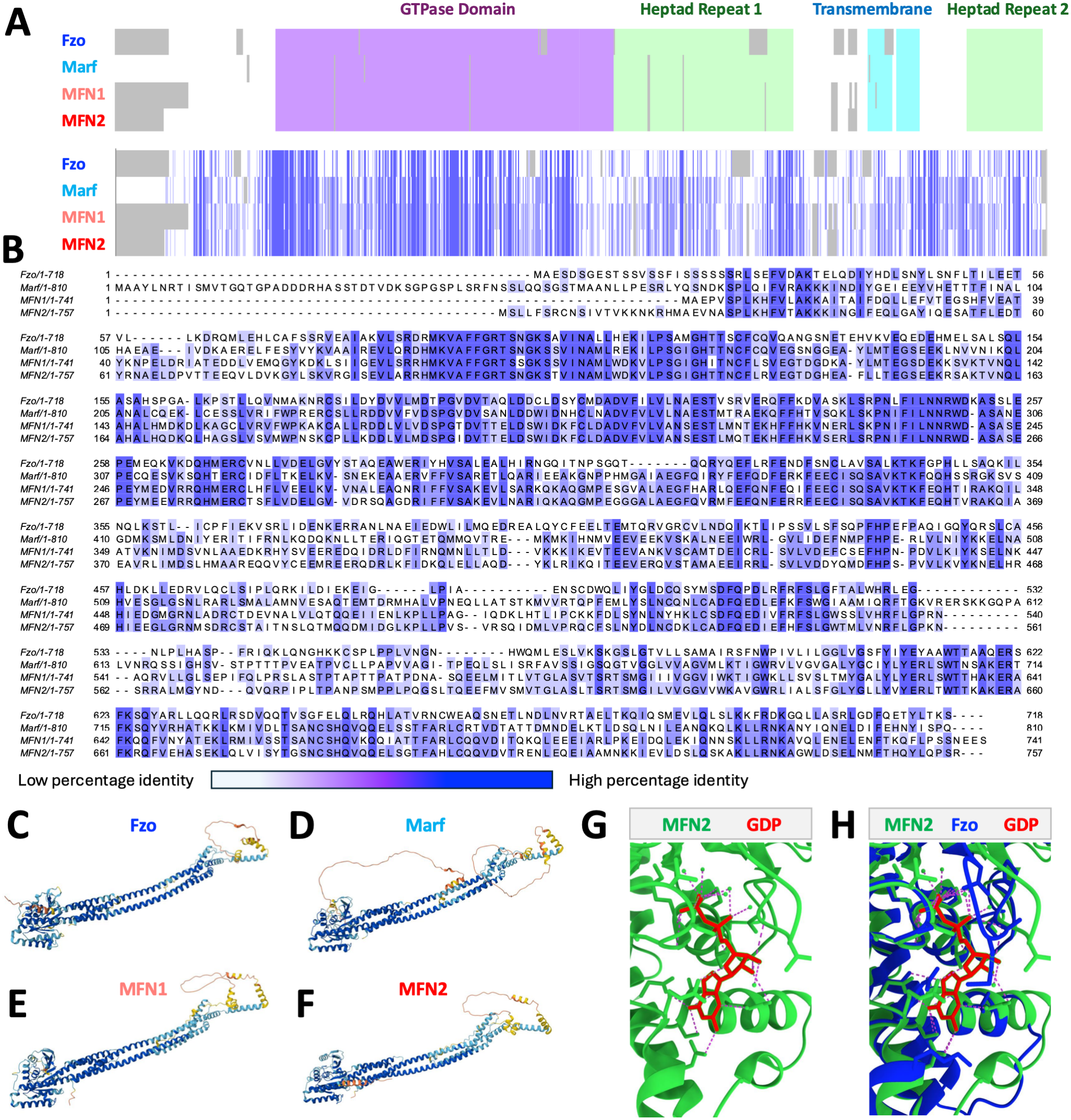
Mitofusin architecture is conserved despite extensive sequence divergence. **(A)** Domain architecture of *Drosophila melanogaster* Fuzzy onions (Fzo) and Marf and *Homo sapiens* MFN1 and MFN2. Annotated regions include the GTPase domain (purple), heptad repeat 1 (HR1; green), transmembrane region (cyan), and heptad repeat 2 (HR2; green). Gray denotes sequence outside the annotated regions. The lower panel shows conservation across the four-protein alignment. **(B)** Multiple sequence alignment of Fzo, Marf, MFN1, and MFN2, shaded by percentage identity; darker blue indicates greater identity at a position. Conservation is prominent within the GTPase domain, including nucleotide-binding motifs, whereas the N-terminal and intervening regions are more variable. **(C–F)** AlphaFold-predicted structures of Fzo (**C**), Marf (**D**), MFN1 (**E**), and MFN2 (**F**), colored by predicted local confidence (pLDDT; blue, higher confidence; warmer colors, lower confidence). All four models share an N-terminal GTPase domain connected to an extended helical region. **(G)** Experimental structure of the human MFN2 GTPase domain bound to GDP. GDP is shown in red, nucleotide-coordinating residues are shown as sticks, and dashed magenta lines indicate the interactions depicted in the structure. **(H)** Superposition of the MFN2 GDP-binding pocket (green) and the AlphaFold-predicted Fzo GTPase domain (blue). GDP from the MFN2 structure is shown in red. The similar arrangement of residues around the nucleotide-binding pocket is consistent with conservation of the GTPase fold despite sequence divergence.

Comparison of *D. melanogaster* and human mitofusins revealed extensive primary sequence divergence despite preservation of the canonical mitofusin domain organization (Fig. 5A–B). Fzo, Marf, MFN1, and MFN2 each contained an N-terminal GTPase domain, the heptad-repeat regions HR1 and HR2, and a near-C-terminal transmembrane region. Sequence conservation was concentrated within the GTPase domain and its nucleotide-binding motifs, whereas the N-terminal extensions, interdomain linkers, and loop regions were more divergent. AlphaFold models predicted that all four proteins shared a similar overall fold, comprising an N-terminal GTPase domain connected to an extended helical bundle (Fig. 5C–F). Prediction confidence was highest across this conserved structural core and lower primarily within loop regions and poorly conserved sequence segments.

Comparative sequence analysis revealed conservation of positions implicated in mitofusin function (El Fissi et al., 2018; Varuk et al., 2025) (Supplementary Fig. S3). Twelve of the sixteen positions corresponding to reported CMT2A-associated substitutions were conserved among Fzo, Marf, MFN1, and MFN2: 11 were identical, and one differed by a conservative lysine/arginine substitution. All four divergent positions fell outside the annotated GTPase domain. This conservation is consistent with retention of sequence features important for core mitofusin activity.

Conservation extended to the GTPase active site, which is essential for mitofusin-mediated membrane fusion. Structural alignment of the AlphaFold-predicted Fzo GTPase domain with the experimentally determined GDP-bound structure of human MFN2 revealed similar organization of the nucleotide-binding pocket (Fig. 5G–H). Fzo residues corresponding to those that coordinate GDP in MFN2 occupied comparable predicted spatial positions, consistent with conservation of the nucleotide-binding core despite the proteins’ low sequence identity.

### Ectopically expressed Fzo localizes to mitochondria in diverse cell types

We next asked whether Fzo retained the capacity to target mitochondria across different tissues, similar to the broadly expressed mitofusin, Marf. To test mitochondrial localization, we generated a transgenic *D. melanogaster* line that permits expression of Fzo, fused at its C terminus to EGFP and the engineered peroxidase APEX2, under control of cell type and/or tissue specific promoters using the bipartite GAL4-UAS system (Brand and Perrimon, 1993a). Ectopic expression in premeiotic germ cells revealed extensive overlap between EGFP and a mitochondrial marker, mito-mCherry, consistent with mitochondrial localization of the fusion protein (Fig. 6A).

**Figure 6.**
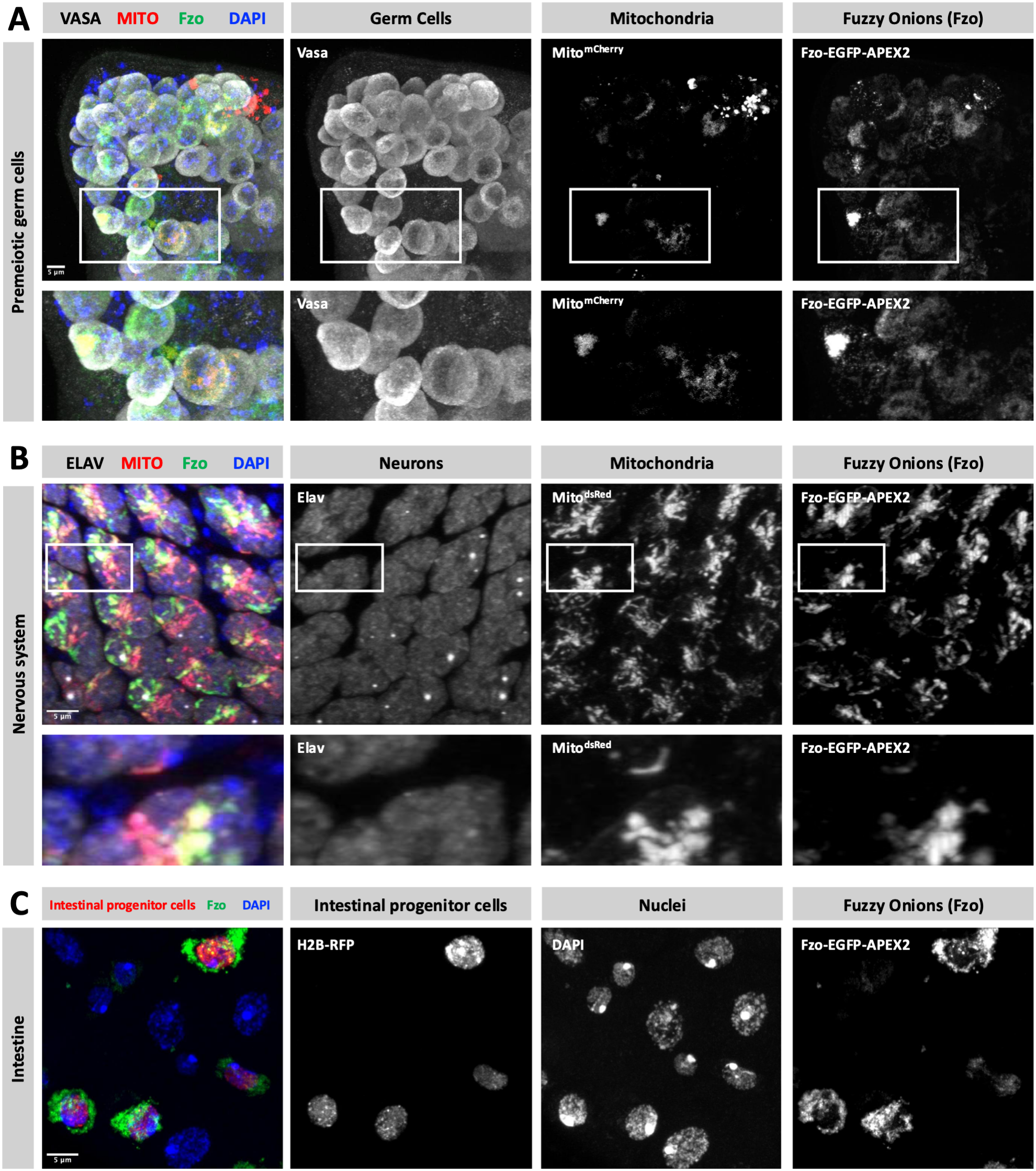
Ectopic Fzo retains mitochondrial targeting in germ cells and neurons and is expressed in intestinal progenitor cells. **(A)** Representative confocal z-projections of premeiotic germ cells expressing UAS–Fzo–EGFP–APEX2 under the control of *nos*-GAL4::VP16 and co-expressing the mitochondrial marker mito-mCherry. Vasa labels germ cells (white), mito-mCherry labels mitochondria (red), Fzo–EGFP–APEX2 is shown in green, and DAPI labels nuclei (blue). **(B)** Representative confocal images of R1 photoreceptor neurons expressing UAS–Fzo–EGFP–APEX2 under the control of elav-GAL4 and co-expressing the mitochondrial marker mito-dsRed. Elav labels neurons (white), mito-dsRed labels mitochondria (red), Fzo–EGFP–APEX2 is shown in green, and DAPI labels nuclei (blue). In **A** and **B**, boxed regions in the upper images are enlarged below. Overlap between Fzo–EGFP–APEX2 and the mitochondrial markers supports mitochondrial localization in premeiotic germ cells and neurons. **(C)** Representative confocal images of intestinal progenitor cells ectopically expressing UAS–Fzo–EGFP–APEX2 under the control of the RU486-inducible 5961GS driver following RU486 treatment. Co-expressed histone H2B–RFP labels intestinal progenitor-cell nuclei (red), Fzo–EGFP–APEX2 is shown in green, and DAPI labels nuclei (blue). Individual channels are shown in grayscale in **A**–**C**. Scale bars, 5 μm in the overview images.

We then examined localization of ectopic Fzo in somatic tissues. Expression using a pan-neuronal driver revealed overlap between EGFP and mito-dsRed in ELAV-positive R1 photoreceptor neurons, supporting mitochondrial localization outside the germline (Fig. 6B). We also expressed the Fzo fusion protein in intestinal stem cells and enteroblasts using the RU486-inducible 5961“GeneSwitch” driver (Mathur et al., 2010). Following induction, EGFP was detected in cells marked by the nuclear reporter H2B–RFP, with a punctate cytoplasmic distribution (Fig. 6C). Together, these observations demonstrate that ectopically expressed Fzo retains mitochondrial targeting in premeiotic germ cells, neurons and intestinal stem and progenitor cells.

### The role of Fzo in nebenkern formation is unique

We next tested whether the conserved architecture and mitochondrial targeting of Fzo was sufficient to substitute for Marf depletion. Given the evolutionary divergence between Marf and Fzo, we predicted that the two mitofusins would exhibit unique properties. This hypothesis is strengthened by initial descriptions of *fzo* mutant phenotypes in flies in which the Marf gene is intact. The male germline provides two complementary contexts for this comparison: our work showed that Marf supports mitochondrial maintenance in germline stem cells (GSCs) and spermatogonia (Sênos Demarco et al., 2019), whereas Fzo is required for the extensive mitochondrial fusion associated with nebenkern formation after meiosis and subsequent spermatid differentiation (Hales and Fuller, 1997; Hwa et al., 2002). During this transition, mitochondria aggregate and fuse into the nebenkern, whose two mitochondrial derivatives subsequently elongate alongside the developing axoneme (reviewed by Vedelek et al., 2024) (Supplementary Fig. S4).

We first asked whether Fzo retained the Marf-like activity required during early germ-cell development. We previously showed that disruption of mitochondrial fusion causes mitochondrial fragmentation, germline stem cell loss, and altered lipid homeostasis (Sênos Demarco et al., 2019). Depletion of *Marf* in early germ cells results in severe mitochondrial fragmentation and markedly depletes the Vasa-positive germ-cell population (Fig. 7A–B; Supplementary Fig. S5A–B). However, ectopic expression of Fzo restored germ-cell abundance to near-control levels (Fig. 7B–F; Supplementary Fig. S5A). Expression of the evolutionarily distinct human MFN1 yielded intermediate germ-cell counts, whereas counts remained low with hMFN2 expression (Fig. 7B–F; Supplementary Fig. S5B). Immunostaining confirmed detectable hMFN2 expression and mitochondrial localization, arguing against complete absence of the protein or gross mitochondrial mistargeting as explanations for its limited rescue of the Marf depletion phenotypes (Supplementary Fig. S5C). Thus, despite its extensive sequence divergence and specialization for spermatogenesis, Fzo retained the capacity to support Marf-dependent early germ cell maintenance, even better than human MFNs.

**Figure 7.**
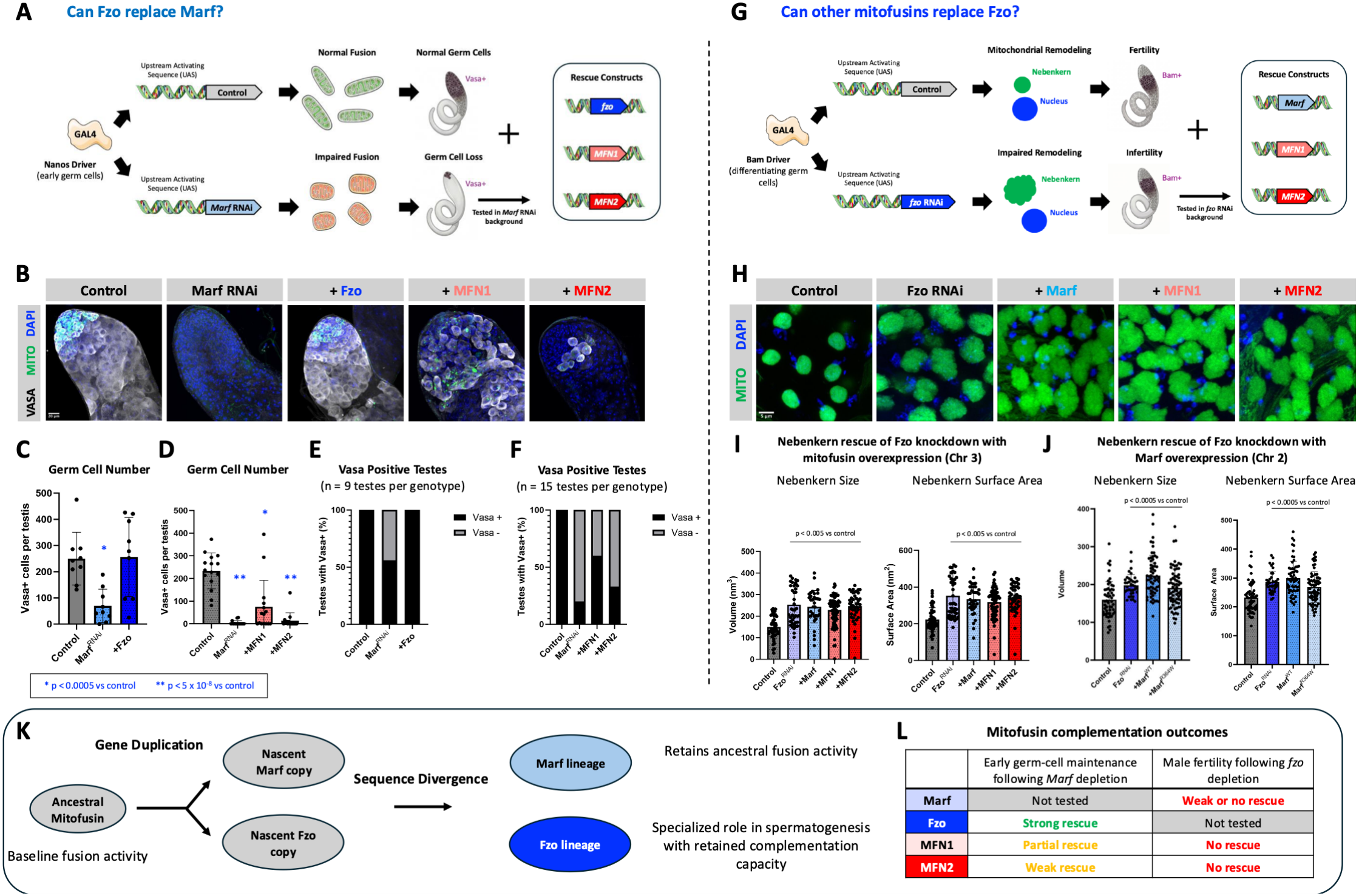
Fzo supports Marf-dependent early germ-cell maintenance, while mitofusin overexpression does not restore normal nebenkern morphology after *fzo* depletion. (**A**) Experimental strategy testing whether Fzo can substitute for Marf in early germ cells. Marf was depleted using *nanos*-GAL4, and complementation was tested by expressing Fzo, human MFN1, or human MFN2 in the Marf-RNAi background. **(B)** Representative confocal images of testes of the indicated genotypes. Vasa-positive germ cells are shown in white, mitochondria in green, and nuclei in blue. Scale bar, 20 μm. Vasa signal is displayed in white for consistency across the independently imaged Fzo and MFN1/MFN2 rescue cohorts; images from the MFN1/MFN2 cohort with the original red Vasa display are provided in Supplementary Figure S5. (**C–D**) Quantification of Vasa-positive germ cells per testis in the Fzo-rescue cohort (**C**; n = 9 testes per genotype) and the separate MFN1/MFN2-rescue cohort (**D**; n = 15 testes per genotype). Fzo restored germ-cell numbers to near-control levels. The chromosome II Fzo–EGFP–APEX2 transgene was tested with a chromosome III Marf-RNAi transgene, whereas the chromosome III human MFN1 and MFN2 transgenes were tested with a chromosome II Marf-RNAi transgene; these cohorts were therefore presented and analyzed separately. Points represent individual testes, and bars show mean ± SD. Asterisks indicate significant differences relative to control: *p < 0.0005; **p < 5 × 10⁻⁸. (**E–F**) Proportion of testes containing Vasa-positive germ cells in the Fzo-rescue cohort (**E**; n = 9 testes per genotype) and the MFN1/MFN2-rescue cohort (**F**; n = 15 testes per genotype). (**G**) Experimental strategy testing whether other mitofusins can substitute for Fzo during spermatogenesis. *fzo* was depleted in differentiating male germ cells using *bam*-GAL4, and complementation was tested by expressing *Drosophila* Marf, human MFN1, or human MFN2 in the *fzo*-RNAi background. (**H**) Representative confocal images of mitochondrial organization in testes of the indicated genotypes from the initial complementation experiment using chromosome III rescue transgenes. Mitochondria are shown in green and nuclei in blue. Scale bar, 5 μm. (**I–J**) Quantification of nebenkern volume and surface area following *fzo* depletion. In the chromosome III rescue cohort (**I**), Marf, MFN1, or MFN2 overexpression did not restore these measures to control levels. In the chromosome II cohort (**J**), nebenkern volume and surface area were measured following overexpression of wild-type Marf or Marf^R364W^. Comparisons with control are indicated in the panels. Fertility assays are shown in Supplementary Figure S6. (**K**) Proposed model of functional divergence following the drosophilid Marf–*fzo* duplication. (**L**) Summary of complementation outcomes for early germ-cell maintenance following Marf depletion and male fertility following *fzo* depletion.

We next determined whether Marf, hMFN1 or hMFN2 could support spermatogenesis following *fzo* depletion (Fig. 7G). RNAi-mediated depletion of *fzo* in differentiating male germ cells disrupted mitochondrial remodeling during nebenkern formation and yielded no progeny in fertility assays (Fig. 7H–I; Supplementary Fig. S6A–B), similar to phenotypes observed in flies homozygous mutant for *fzo* (Hales and Fuller, 1997). Expression of Marf, human MFN1, or human MFN2 failed to restore normal nebenkern morphology, with individual nebenkern measurements showing larger volumes and surface areas, relative to controls (Fig. 7I). In addition, none of these constructs restored male fertility (Supplementary Fig. S6B), despite both MFN2 and HA-tagged Marf being detected at the nebenkern (Supplementary Fig. S6C–D).

Pathogenic variants of hMFN2 cause Charcot–Marie–Tooth disease type 2A (CMT2A), an inherited sensorimotor axonal neuropathy and the most common axonal form of CMT (Abati et al., 2024). Despite retaining conserved residues at most examined MFN2 disease-associated sites, Fzo and Marf differ at the position corresponding to MFN2^R364^. Interestingly, a Marf variant mimicking MFN2^R364W^ (Marf^R364W^-like) was previously shown to enhance mitochondrial fusion and impair locomotor performance in flies (El Fissi et al., 2018). Therefore, we tested whether this previously reported fusion-enhancing substitution could improve the ability of Marf to compensate for *fzo* depletion. Across four independent experiments, ectopic expression of Marf^R364W^-like and Marf^WT^ constructs failed to restore nebenkern morphology and only modestly increased the number of progeny produced, relative to *fzo* knockdown alone (Fig. 7J; Supplementary Fig. S6E–F), indicating that the Marf^R364W^-like substitution provided no additional rescue benefit over Marf^WT^. Together, these experiments demonstrate that Fzo can substitute for Marf, despite extensive sequence divergence (Fig. 7K–L). However, Marf is unable to completely substitute for loss of *fzo*, even when gain-of-function mutations engineered to enhance fusion capability were tested. Therefore, Fzo appears to have unique properties among animal mitofusins that explain its role in male germline-specific, extreme mitochondrial fusion events.

## DISCUSSION

Our findings support independent origins of the vertebrate MFN1/MFN2 and drosophilid Marf/Fzo paralog pairs through distinct duplication mechanisms. Successive whole-genome duplications shaped vertebrate mitofusin repertoires, whereas the gene structure and chromosomal location of *fzo* support a retrotransposition origin in the lineage leading to the sampled *Drosophila* species. These duplications created opportunities for functional divergence, while the resulting paralogs retained core mitofusin architecture; in *Drosophila*, this divergence included Fzo specialization for spermatogenesis.

Yeast Fzo1 and nematode FZO-1 share a name derived from *Drosophila* Fzo (Hales and Fuller, 1997; Hermann et al., 1998; Hwa et al., 2002; Rolland et al., 2009), but our phylogenetic analyses show that these names do not indicate membership in the drosophilid Fzo paralog lineage. Instead, Marf and Fzo form distinct, well-supported clades among the sampled *Drosophila* species, whereas other sampled dipterans generally have one identified mitofusin. Among sampled animals, non-drosophilid proteins called Fzo/FZO—including nematode FZO-1 and the mosquito locus AAEL004471, previously designated *fzo*—fall within the ancestral single-copy metazoan mitofusin lineage from which drosophilid Marf derives, rather than the drosophilid-specific Fzo lineage (Pinch et al., 2023; Whyard et al., 2015). This distinction underscores why phylogenetic analysis is essential for resolving relationships among highly divergent paralogs: shared names alone do not establish orthology or justify direct functional comparisons.

Finding the multi-exon, X-linked *Marf* loci and predominantly intronless, autosomal Fzo-family loci across sampled species supports a model in which *fzo* arose through retrotransposition of a processed transcript from an ancestral *Marf*-like gene. This proposed origin is consistent with the broader “out-of-the-X” pattern of autosomal, often testis-biased, copies derived from X-linked genes (Betrán et al., 2002). Furthermore, the location of *D. melanogaster fzo* within an intron of *cnc* also parallels the nested organization of *Pros28.1A*, a testis-specific autosomal retrogene derived from an X-linked parent and located within an intron of CG42322 (Sorourian and Betrán, 2010). This shared organization provides a precedent for the genomic context of *fzo*, although nesting alone does not establish a retrotransposition origin or explain the acquisition of testis-specific expression. The complementary expression patterns observed in the testis, with prominent *fzo* expression in mid and late spermatocyte populations where *Marf* signal appeared comparatively low, further suggest a developmental component to paralog specialization (Supplementary Fig. S2C). However, *fzo* was not identified in a previous survey of out-of-the-X genes (Betrán et al., 2002). The substantial sequence divergence between *fzo* and *Marf* may have complicated recognition of the two genes as an ancestral–derived pair based on sequence similarity alone. Given the inferred age of the duplication, transient retrotransposition signatures, such as a poly(A)-derived tract or target-site duplication, may also have eroded over time. Thus, the retrotransposition model is supported by combined phylogenetic, gene-structure, and chromosomal evidence, although an insertion signature has not been established.

Although the sequence has diverged considerably, Fzo retains core mitofusin architecture, including a predicted nucleotide-binding pocket resembling that of GDP-bound MFN2 (Fig. 5). Ectopically expressed, tagged Fzo localized to mitochondria in premeiotic germ cells, R1 photoreceptor neurons, and intestinal stem and progenitor cells demonstrating the ability to target mitochondria outside of the endogenous expression domain (Fig. 6B–C). Genetic experiments revealed a lack of functional redundancy: while ectopic *fzo* restored early germ-cell maintenance following *Marf* depletion, additional Marf expression failed to restore nebenkern morphology and only partially restored fertility following *fzo* depletion (Fig. 7; Supplementary Fig. S5 and S6). This asymmetry suggests that a specialized role for Fzo may involve protein-intrinsic or regulatory properties, in addition to conserved mitofusin activity. Comparisons of Marf and Fzo under matched expression conditions could help distinguish intrinsic functional differences or asymmetric partitioning of ancestral functions from simply differences in levels of expression (Force et al., 1999; Innan and Kondrashov, 2010). Strikingly, hMFN1 and hMFN2 also failed to fully rescue phenotypes resulting from depletion of Marf in early germ cells and Fzo in spermatocytes, in contrast to rescue in other tissues, such as neurons and muscle, indicating that mitochondrial dynamics during spermatogenesis could be under unique regulatory controls (Debattisti et al., 2014; Dorn et al., 2011).

Crystal structures of truncated or engineered human MFN1 and MFN2 constructs, and of a truncated yeast Fzo1 construct, have provided insight into nucleotide-dependent conformational changes and mitofusin assembly (Cao et al., 2017; Huang et al., 2025; Li et al., 2019). However, to our knowledge, no experimentally determined structure has been reported for drosophilid Fzo; its structural features remain based on prediction. These domain-level structures provide a framework for testing how the predicted architecture of Fzo relates to biochemical activity and membrane topology. Future experiments could test whether a role for Fzo in extreme mitochondrial fusion depends on specific structural elements or interactions with other proteins that promote fusion or restrain fission. An experimentally determined Fzo structure, together with functional tests of candidate regulatory domains and interaction partners, will help distinguish these possibilities.

Despite the divergence of Fzo from Marf and vertebrate mitofusins, Fzo contains conserved residues at most sites associated with CMT2A (Supplementary Fig. S3). Previous work showed that a Marf variant mimicking MFN2^R364W^ promotes mitochondrial hyperfusion in motor neurons; CMT2A-mimetic Marf variants were also associated with locomotor deficits in flies (El Fissi et al., 2018). By contrast, the corresponding Marf^R364W^-like construct provided no greater rescue, when compared to wild-type Marf, in fertility assays upon *fzo* depletion (Supplementary Fig. S6E). This observation also suggests that unique roles of Fzo may extend beyond enhanced mitochondrial fusion.

Our work also lays the foundation to ask whether paralog-specific mitofusin activities could inform variant-specific approaches to treating patients with CMT2A. In *Drosophila* models, R364W- and L76P-like Marf variants promoted mitochondrial hyperfusion and locomotor defects, and Drp1 overexpression ameliorated their mitochondrial and locomotor phenotypes. By contrast, R94Q- and T105M-like Marf variants impaired fusion, and Drp1 overexpression did not rescue the R94Q-like phenotype (El Fissi et al., 2018). Because Fzo retains mitofusin activity while differing functionally from Marf, it is possible to test whether Fzo, as an alternative fusion protein, can ameliorate the effects of selected fusion-defective hMFN2 variants. Testing Fzo and engineered variants in allele-specific neuronal models could reveal whether distinct mitofusins can rebalance mitochondrial dynamics for particular disease variants, providing a starting point for evaluating mechanism-matched therapeutic strategies.

## MATERIALS AND METHODS

### Identification of mitofusin homologs

Mitofusin homologs were identified through iterative BLASTP (Altschul et al., 1990; Camacho et al., 2009) and TBLASTN (Altschul et al., 1990) searches of publicly available protein sequences and genome assemblies using human MFN1 and MFN2 and *Drosophila melanogaster* Marf and Fzo as queries. Protein sequences were retrieved primarily from the National Center for Biotechnology Information (NCBI) Protein database (Sayers et al., 2024), and reviewed UniProtKB/Swiss-Prot entries were used to verify query identities and protein annotations (The UniProt Consortium et al., 2025). Candidate homologs were evaluated based on sequence similarity, protein length, conservation of the GTPase, helical/coiled-coil, and transmembrane regions, genomic context, and phylogenetic distribution. Domain architecture was evaluated using InterPro (Blum et al., 2025).

When multiple protein isoforms were available from a single locus, we retained the longest well-supported isoform that contained the expected mitofusin domain architecture. Candidate duplicates were retained only when evidence supported their origin from distinct genomic loci, including separate Gene IDs, nonoverlapping genomic coordinates, conserved synteny, or other locus-specific genomic evidence. Redundant isoforms and incomplete or poorly supported protein sequences were excluded before multiple-sequence alignment and phylogenetic analysis. Protein accessions, Gene IDs, taxonomic assignments, and genomic coordinates, when available, are provided in Supplementary Table S1.

Taxon sampling spanned vertebrates, cephalochordates, tunicates, hemichordates, echinoderms, lophotrochozoans, cnidarians, sponges, placozoans, nematodes, and arthropods. Vertebrates were sampled more densely to investigate the origin and subsequent diversification of MFN1 and MFN2 and to determine whether additional mitofusin copies corresponded to established lineage-specific whole-genome duplications (Brunet et al., 2006; Dehal and Boore, 2005). To investigate the origin of Fzo, we included 24 drosophilid species for which both Marf and Fzo were recovered, together with non-drosophilid dipterans and representatives of Blattodea, Coleoptera, Hymenoptera, Lepidoptera, Hemiptera, and Thysanoptera. Eight additional drosophilid species—*Drosophila albomicans*, *D. ananassae*, *D. hydei*, *D. miranda*, *D. mojavensis*, *D. montana*, *D. persimilis*, and *D. pseudoobscura*—contained identifiable Fzo-like genomic loci, but no Fzo protein sequences meeting our inclusion criteria were validated for these species. These incomplete records were not interpreted as evidence of secondary gene loss. Crustaceans and chelicerates were included to provide broader comparisons of mitofusin diversity across arthropods.

Mitofusin homologs from seven fungal species—*Trametes versicolor*, *Schizosaccharomyces pombe*, *Saccharomyces cerevisiae*, *Candida albicans*, *Coprinopsis cinerea*, *Cryptococcus neoformans*, and *Mycosarcoma maydis* (formerly *Ustilago maydis*)—were included as outgroups.

### Multiple-sequence alignment and alignment curation

The final dataset of 260 curated mitofusin proteins was aligned using MAFFT v7.526 with automatic strategy selection (--auto) and automatic thread allocation (--thread −1; eight threads were used) (Katoh and Standley, 2013). MAFFT selected the FFT-NS-i strategy, which uses an initial progressive alignment followed by up to two iterative-refinement cycles. The resulting alignment contained 1,734 positions and was trimmed using ClipKIT v2.7.0 in smart-gap mode (Steenwyk et al., 2020). ClipKIT removed 298 positions (17.2%), producing a curated alignment containing 1,436 amino acid positions. The unaligned protein sequences, MAFFT alignment, and ClipKIT-trimmed alignment are provided in Supplementary Data S1.

Alignment integrity was evaluated by mapping annotated features of canonical human MFN2 isoform 1 (UniProtKB O95140-1; sequence-identical to NP_001121132.1 in our dataset) onto the curated alignment (The UniProt Consortium et al., 2025). UniProt-defined intervals included the dynamin-type GTPase domain (residues 93–342) and two predicted coiled-coil regions (residues 391–434 and 695–738). We additionally evaluated an operationally defined C-terminal hydrophobic interval spanning residues 605–647, which encompasses the membrane-associated region described in previous mitofusin topology studies (Mattie et al., 2018; Rojo et al., 2002). The complete reference intervals were retained following alignment curation. Mean non-gap occupancy, calculated across all 260 sequences and alignment positions corresponding to each MFN2 interval, was 98.8% for the GTPase domain, 99.2% for the first coiled-coil region, 97.9% for the C-terminal hydrophobic interval, and 99.0% for the second coiled-coil region. The UniProt-annotated G1–G5 GTPase motifs remained aligned and strongly conserved.

The curated alignment was screened for invalid characters, empty sequences, all-gap columns, outlying ungapped sequence lengths, and elevated per-sequence gap content. Sixteen ambiguous X residues distributed across six proteins were retained and treated as unknown amino acid states. Sequence labels were standardized using the format Species__provisional-family-assignment__NCBI-protein-accession, with spaces in species names replaced by underscores.

### Maximum-likelihood phylogenetic reconstruction

A maximum-likelihood phylogeny was inferred from the curated protein alignment using IQ-TREE v3.1.2 (Wong et al., 2026). ModelFinder Plus selected the best-fitting substitution model according to the Bayesian information criterion (Kalyaanamoorthy et al., 2017), identifying Q.INSECT+F+R8 (Minh et al., 2021). This model combines the Q.INSECT amino acid replacement matrix with empirical amino acid frequencies (+F) and FreeRate among-site rate heterogeneity with eight rate categories (+R8).

Branch support was evaluated using 1,000 replicates of the SH-like approximate likelihood-ratio test (Guindon et al., 2010) and 1,000 ultrafast bootstrap replicates (Hoang et al., 2018). Nearest-neighbor interchange optimization (-bnni) was applied to the ultrafast bootstrap trees to reduce potential support inflation caused by model violations. The analysis used a random seed of 12,345. IQ-TREE detected identical aligned MFN2 sequences from *Oncorhynchus mykiss*, *O. tshawytscha*, *Salmo salar*, and *S. trutta*. The *S. salar* and *S. trutta* sequences were temporarily omitted during tree inference and automatically reinserted as zero-length tips in the output tree.

The maximum-likelihood tree was rooted post hoc on the branch separating the seven fungal mitofusin homologs from the metazoan sequences and was visualized and annotated using Interactive Tree of Life (Letunic and Bork, 2024). The complete, rooted phylogeny, including terminal labels and SH-aLRT/ultrafast-bootstrap support values, is presented in Supplementary Figure S1. Supplementary Data S2 contains the IQ-TREE maximum-likelihood tree, the rooted tree used to generate Supplementary Figure S1, bootstrap and branch-support outputs, the IQ-TREE report and run log, and the iTOL annotation files. A file manifest in Supplementary Data S2 identifies the remaining analysis outputs.

### Inference of mitofusin duplication events

The mitofusin gene tree was manually compared with established metazoan relationships to assess the placement of major gene-duplication events (Laumer et al., 2019; Misof et al., 2014). No formal gene tree–species tree reconciliation algorithm was applied, and the analysis was not intended to estimate genome-wide rates of gene duplication or loss. Candidate duplications were inferred when the gene tree contained distinct, lineage-restricted paralog clades whose taxonomic distributions were consistent with a duplication along the lineage leading to the sampled paralogs.

SH-aLRT and ultrafast-bootstrap support, taxonomic distribution, sequence identity, Gene IDs, genomic positions, and available syntenic information were considered jointly when distinguishing gene duplications from alternative isoforms, redundant annotations, incomplete taxonomic sampling, and potential assembly artifacts. No single criterion was considered sufficient on its own. Putative gene loss was inferred only when an expected homolog was absent from the available protein annotations and could not be recovered through TBLASTN searches of a sufficiently complete genome assembly; all other absences were treated as unresolved.

The curated mitofusin distribution and inferred duplication events were mapped onto a simplified species phylogeny (Laumer et al., 2019; Simion et al., 2017) to generate the model shown in Figure 2A. This framework was used to evaluate whether the divergence of vertebrate MFN1 and MFN2 was consistent with the ancient vertebrate whole-genome duplications (Dehal and Boore, 2005; Putnam et al., 2008), whether the divergence of teleost Mfn1a and Mfn1b was consistent with the teleost-specific whole-genome duplication (Jaillon et al., 2004), and whether an independent duplication gave rise to the Marf/Fzo paralog pair within drosophilids. These placements represent integrative evolutionary hypotheses based on the mitofusin gene tree, homolog distribution, genomic context, and established species and whole-genome-duplication relationships.

### Focused duplication datasets and codon alignments

Selection analyses used focused datasets representing four mitofusin duplication events. The drosophilid dataset comprised matched Marf and Fzo coding sequences from 24 *Drosophila* species and a *Musca domestica* mitofusin outgroup (49 sequences). The vertebrate dataset comprised matched MFN1 and MFN2 coding sequences from 24 nonteleost vertebrates and a *Branchiostoma floridae* mitofusin outgroup (49 sequences). The teleost dataset comprised matched Mfn1a and Mfn1b coding sequences from nine species and MFN1 orthologs from spotted gar, frog, chicken, and human, representing lineages that diverged before the teleost-specific whole-genome duplication (Jaillon et al., 2004) (22 sequences). The salmonid dataset comprised two retained Mfn1b ohnologs from each of eight salmonid species and single-copy *mfn1b* orthologs from northern pike, Atlantic cod, medaka, and zebrafish as outgroups from lineages that diverged before the salmonid-specific whole-genome duplication (Lien et al., 2016) (20 sequences). Sequence accessions, orthology assignments, and branch classifications are provided in Supplementary Table S2.

Coding sequences were verified to be divisible by three, to contain no internal stop codons, and to translate to their corresponding protein sequences. Proteins were aligned separately for each dataset using the L-INS-i algorithm in MAFFT v7.526 with up to 1,000 iterative-refinement cycles (Katoh and Standley, 2013). Protein alignments were trimmed using ClipKIT v2.7.0 in smart-gap mode (Steenwyk et al., 2020), and the retained amino-acid positions were projected onto the corresponding coding sequences to generate protein-guided codon alignments. The final drosophilid, vertebrate, teleost, and salmonid alignments contained 772, 760, 786, and 767 codon columns, respectively. Alignment-trimming statistics are provided in Supplementary Table S2. All alignment gaps spanned complete codons, and translation of each codon alignment was verified against its corresponding trimmed protein alignment.

### Focused phylogenetic reconstruction and salmonid topology validation

Maximum-likelihood phylogenies were inferred separately from the four focused protein alignments using IQ-TREE v3.1.2 (Wong et al., 2026). ModelFinder Plus selected the best-fitting amino-acid substitution model according to the Bayesian information criterion (Kalyaanamoorthy et al., 2017): Q.PLANT+F+I+G4 for the drosophilid dataset and Q.PLANT+I+G4 for the vertebrate, teleost, and salmonid datasets (Minh et al., 2021). Branch support was evaluated using 1,000 SH-like approximate likelihood-ratio test replicates (Guindon et al., 2010) and 1,000 ultrafast-bootstrap replicates (Hoang et al., 2018), with nearest-neighbor interchange optimization (-bnni). All analyses used a random seed of 12,345.

The drosophilid and vertebrate topologies were rooted using the *M. domestica* and *B. floridae* mitofusins, respectively. The teleost and salmonid topologies were rooted using sequences from lineages that diverged before the corresponding duplication events. Numerical branch-support labels were removed before codon-model analysis. Protein-derived branch lengths were retained as starting values and subsequently re-estimated under the HyPhy codon-substitution models.

Because the unconstrained salmonid tree placed northern pike Mfn1b as the sister lineage to one of the two salmonid Mfn1b ohnolog clades, salmonid orthology was further evaluated using a 32-protein diagnostic dataset. This dataset comprised three MFN1-family homologs from each of eight salmonid species and matched Mfn1a and Mfn1b sequences from northern pike, Atlantic cod, medaka, and zebrafish. The analysis recovered two individually monophyletic salmonid Mfn1b groups corresponding to the retained ohnologs, but it did not place those groups together to the exclusion of northern pike Mfn1b.

The unconstrained topology was compared with a minimally constrained topology requiring the two salmonid Mfn1b ohnolog groups to be reciprocally monophyletic and collectively monophyletic relative to the pre-Ss4R outgroups. The topologies were compared using an approximately unbiased test (Shimodaira, 2002) with 10,000 RELL resamplings (Shimodaira and Hasegawa, 2001). The constrained topology had a log-likelihood 8.17 units lower than that of the unconstrained topology but was not rejected (AU *P* = 0.132). The Ss4R-constrained topology was therefore used for the salmonid codon-model analyses, consistent with independent whole-genome-duplication and synteny evidence (Lien et al., 2016).

### Tests for episodic diversifying selection on duplication stems

Episodic diversifying selection immediately following each duplication was tested using the aBSREL v2.6 implementation (Smith et al., 2015) in HyPhy v2.5.101 (Kosakovsky Pond et al., 2020). The two daughter branches immediately descending from each focal duplication were designated *a priori* as foreground branches. All remaining branches contributed to model fitting but were not tested individually.

Analyses used the universal genetic code, allowed synonymous substitution rates to vary among sites, and initially permitted only single-nucleotide substitutions. For each foreground branch, aBSREL adaptively inferred the number of nonsynonymous-to-synonymous rate-ratio (ω) classes supported by the data. It then compared a null model in which all site classes were constrained to ω ≤ 1 with an alternative model allowing a proportion of sites to evolve with ω > 1. HyPhy-adjusted *P* values accounted for testing two foreground branches within each dataset using the Holm procedure (Aickin and Gensler, 1996).

When a foreground branch was significant under the single-nucleotide-substitution model, the analysis was repeated using a model permitting instantaneous double-nucleotide substitutions (Venkat et al., 2018). A stem-selection signal was considered robust only if it remained significant in this multiple-hit sensitivity analysis.

### Tests for changes in selective intensity between paralog lineages

Long-term changes in selective intensity were tested using RELAX v4.7 (Wertheim et al., 2015) implemented in HyPhy v2.5.101 (Kosakovsky Pond et al., 2020). In the primary analyses, descendant branches from one paralog clade were assigned to the test set and descendant branches from its sister clade were assigned to the reference set. The immediate postduplication daughter stems and all outgroup branches were left unclassified.

The prespecified test/reference comparisons were Fzo/Marf for drosophilids, MFN2/MFN1 for vertebrates, Mfn1b/Mfn1a for teleosts, and Mfn1b-B/Mfn1b-A for salmonids. RELAX estimates a selection-intensity parameter, *K*, that transforms the reference distribution of nonsynonymous-to-synonymous rate ratios (ω) on the test branches. Values of *K* < 1 indicate relaxation of selection toward neutrality, whereas values of *K* > 1 indicate intensification of selection away from neutrality. Significance was evaluated using a likelihood-ratio test comparing an alternative model in which *K* was estimated with a null model in which *K* was fixed at 1.

Analyses used the universal genetic code, allowed synonymous substitution rates to vary among sites, and permitted only single-nucleotide substitutions. Primary RELAX *P* values were corrected across the four prespecified duplication comparisons using the Holm procedure (Aickin and Gensler, 1996).

For each duplication, a sensitivity analysis included the two immediate postduplication daughter stems in their respective test and reference sets. An additional teleost sensitivity analysis excluded the matched threespine stickleback (*Gasterosteus aculeatus*) and Asian arowana (*Scleropages formosus*) paralogs. When HyPhy indicated sensitivity to model initialization or a relatively flat likelihood surface, RELAX was repeated using 100 starting points, a grid size of 2,000, and the minimal model-initialization option. The solution with the highest likelihood was retained. This enhanced optimization procedure was applied to the teleost stem-inclusive analysis and to both salmonid RELAX analyses.

### Analysis of public mitofusin expression datasets

Whole-adult *fzo* expression across eight drosophilid species was examined using reported reads per kilobase of transcript per million mapped reads (RPKM) values from GEO accession GSE43321 (Chen et al., 2014), accessed September 17, 2026. Species-specific values were extracted from rows annotated as *fzo* in the downloaded expression table. Male and female values were plotted separately for each species. For *D. ficusphila*, values were averaged across two libraries per sex; the remaining species were represented by one pooled library per sex. A pseudocount of 1 was added to each RPKM value to permit plotting on a log_10_ scale. Tissue-level expression of *fzo* and *Marf* in adult male *D. melanogaster* was obtained from FlyAtlas 2 (Leader et al., 2018), accessed September 17, 2026. Database-reported mean fragments per kilobase of transcript per million mapped reads (FPKM) values were plotted for all available adult male tissues. Single-nucleus expression patterns in adult *D. melanogaster* testes were examined using the Fly Cell Atlas dataset “[FCA] Testis, 10x, Relaxed,” accessed through ASAP24 on September 30, 2026 (David et al., 2020; Leader et al., 2018; Li et al., 2022). Expression was visualized using the precomputed normalized expression layer /layers/norm_1_asap_seurat, generated using the ASAP implementation of Seurat normalization. Existing annotations were used to group spermatocyte clusters 0–4 as early spermatocytes and clusters 5–6 and 7a, together with populations annotated as spermatocyte, late primary spermatocyte, and maturing primary spermatocyte, as mid and late spermatocytes. Spermatid and elongating spermatid populations were distinguished by color, and remaining populations were shown in gray. Cell-type annotation and gene-expression panels used identical coordinates from the existing UMAP embedding and were downloaded directly from ASAP in SVG format.

### Comparative genomic analyses

Exon–intron organization, chromosomal position, and local gene order were examined in annotated genome assemblies using NCBI Genome Data Viewer and Ensembl (Cunningham et al., 2022). Gene IDs and genomic coordinates were used to distinguish paralogs at separate loci from alternative transcripts of the same locus. For representative vertebrates, the regions surrounding *MFN1* and *MFN2* were compared for conservation of neighboring genes and their relative order. These comparisons were considered alongside the mitofusin gene tree and established vertebrate whole-genome-duplication relationships when evaluating the origin of the two paralog lineages.

To investigate the origin of drosophilid Fzo, the exon–intron structures and chromosomal locations of *Marf* and *fzo* were compared across 24 *Drosophila* assemblies. The presence of an intronless *fzo* locus at an autosomal position, distinct from the intron-containing X-linked *Marf* locus, was evaluated together with homolog distribution in drosophilid and non-drosophilid insects as evidence consistent with retrotransposition. Genome assembly identifiers and versions are provided in Supplementary Table S3. Because gene order and annotation quality vary among assemblies, the proposed duplication mechanisms were inferred from these combined lines of evidence rather than any single genomic feature.

### Protein sequence and structural analyses

Domain architecture of representative mitofusins was annotated using InterPro (Paysan-Lafosse et al., 2023), and pairwise amino acid sequence similarity was assessed using BLASTP (Altschul et al., 1990; Camacho et al., 2009). The positions of the GTPase domain, predicted helical or coiled-coil regions, and C-terminal membrane-associated region were compared across Fzo, Marf, MFN1, and MFN2. Predicted structures of representative homologs were obtained from the AlphaFold Protein Structure Database (Jumper et al., 2021). Structural similarity was assessed using Foldseek (van Kempen et al., 2024), and the predicted models were inspected to compare the overall arrangement of conserved mitofusin regions. For Figure 5G–H, the GDP-bound crystal structure of MFN2 was visualized in UCSF Chimera (Pettersen et al., 2004). The AlphaFold-predicted Fzo structure was superimposed onto the MFN2 structure to compare their spatial organization. Protein and AlphaFold accessions, together with model-confidence information, are provided in Supplementary Table S4.

Published human MFN2 variants associated with Charcot–Marie–Tooth disease type 2A (CMT2A) were mapped to homologous positions in the curated multiple-sequence alignment (El Fissi et al., 2018; Varuk et al., 2025). Residues at these positions were compared among representative MFN1, MFN2, Marf, and Fzo sequences and examined in the corresponding predicted structures.

These comparisons were used to identify conserved positions and lineage-specific substitutions; residue correspondence was assigned from the sequence alignment rather than from structural proximity alone.

### Drosophila stocks and husbandry

Flies were maintained on standard cornmeal–molasses agar medium at 25 °C in a humidity-controlled incubator (Percival) with a light–dark cycle, unless otherwise noted.

The following stocks were obtained from the Bloomington Drosophila Stock Center (BDSC): *UAS-Marf* RNAi-TRiP (BL55189), *UAS-Marf* miRNA.CDS.S (*Marf* RNAi-Bellen; BL67158), *UAS-MFN1* (BL59043), *UAS-MFN2* (BL59044), *UAS-lacZ*[nls] (BL3956), *UAS-disc/RFP* RNAi (BL67852), *UAS-mCherry-mito* (BL66532), and *elav*-GAL4 (BL602358). *UAS-fzo* RNAi-KK (v106072) and *UAS-fzo* RNAi-GD (v1407) were obtained from the Vienna Drosophila Resource Center (VDRC).

*nos-GAL4::VP16*, *bam-GAL4*, and *UAS-Marf* were gifts from M. Van Doren, D. McKearin, and J. Chung, respectively. Chromosome II transgenes expressing wild-type Marf or Marf^R364W^-like were gifts from Thomas Rival. The genomic *Marf–HA* line was provided by H. Sandoval and H. Bellen.

The *UAS-mito-roGFP2* (*UAS-GFP*mito) line was generated previously by our laboratory (Sênos Demarco et al., 2019). To generate UASp–mito-DsRed flies, a sequence encoding the yeast COX4 mitochondrial targeting sequence fused to DsRed was subcloned from a plasmid provided by Dan Gottschling into the P-element–based UASp vector pPW1130 (Addgene). Transgenic flies were generated by BestGene using P-element–mediated transgenesis. Stock identifiers and available genotypes are provided in Supplementary Table S5.

To induce Fzo expression in intestinal progenitor cells, flies carrying the RU486-inducible 5961 GeneSwitch driver and UAS–H2B–RFP reporter were crossed to the UAS–Fzo–EGFP–APEX2 transgenic line. Adult progeny were maintained on food containing 50 µM RU486 for 3 days before intestinal dissection and confocal imaging. H2B–RFP was used to identify driver-expressing cells.

### Generation of the UAS–Fzo-EGFP-APEX2 transgenic fly line

The *Drosophila melanogaster fzo* coding sequence was obtained from a plasmid containing the *fzo* cDNA (a gift from M. Fuller, Stanford University). The *fzo* coding sequence was cloned via In-Fusion recombination (Takara Bio USA) into pUASt*–*EGFP*–*APEX2, which was made by inserting EGFP*–*APEX2 (gift from M. Ellisman) into the vector pUASt attBK7 SfiI BglII EcoRI (gift from M. Rera and D. Walker, UCLA). Fzo was fused in frame at its C terminus to GFP and APEX2, generating the pUASt–Fzo*–*GFP*–*APEX2 expression construct. The final construct was verified by sequencing of the entire pUASt-Fzo*–*EGFP*–*APEX2 locus and then injected into *D. melanogaster* embryos by BestGene Inc. (Chino Hills, CA). A stable transgenic line was generated by φC31 integrase-mediated site-specific insertion at the attP40 docking site on chromosome II [*w1118; UASt–Fzo–EGFP–APEX2, attP40*]. The resulting UAS–Fzo–GFP–APEX2 line was used in the rescue experiments described in this study.

### Rescue of fzo depletion during spermatogenesis

Reciprocal rescue experiments were performed using the GAL4/UAS system (Brand and Perrimon, 1993b). To test whether other mitofusins could substitute for Fzo during spermatogenesis, *fzo* was depleted using *bam*-GAL4:VP16, a driver based on the *bag of marbles* (*bam*) regulatory region (Chen and McKearin, 2003) that activates UAS transgenes in differentiating spermatogonia and early spermatocytes.

In the initial *fzo*-knockdown complementation experiment, experimental flies carried one UAS transgene on chromosome II and another on chromosome III. UAS-*disc*/RFP-RNAi and UAS-*lacZ*[nls] served as chromosome II and III controls, respectively, maintaining two UAS transgenes across genotypes. Control flies carried UAS-*disc*/RFP-RNAi together with UAS-*lacZ*[nls], whereas knockdown flies carried UAS-*fzo*-RNAi together with UAS-*lacZ*[nls]. In rescue genotypes, the chromosome III UAS-*lacZ*[nls] transgene was replaced with UAS-*Marf*, UAS-*MFN1*, or UAS-*MFN2*. In the second experiment, UAS-*fzo*-RNAi was located on chromosome III, and chromosome II carried either a control UAS transgene or a transgene expressing wild-type Marf or Marf^R364W^-like. For both experiments, flies carrying the two UAS transgenes were crossed to the *mito-roGFP; bam*-GAL4 line, with *mito-roGFP* on chromosome II and *bam*-GAL4 on chromosome III. All crosses were performed at 25 °C.

Testes from one-day-old males were examined for mitochondrial organization and nebenkern morphology. Nebenkern volume and surface area were quantified as described under *Immunofluorescence and microscopy*. Separate cohorts of males of the corresponding genotypes were maintained at 29 °C for 10 days after eclosion and tested as described under *Male fertility assays*. Human MFN2 localization was evaluated by immunostaining testes expressing UAS-*MFN2* under *bam*-GAL4. Marf localization was evaluated in a separate experiment using a genomic *Marf–HA* transgene, distinct from the UAS-*Marf* constructs used for rescue.

### Rescue of Marf depletion in early germ cells

To test whether Fzo or human mitofusins could substitute for Marf in early male germ cells, *Marf* was depleted using *nos*-GAL4::VP16. This driver uses regulatory sequences from *nanos* (*nos*) to drive expression in germline stem cells and early germ cells (Van Doren et al., 1998). Because we previously found that *Marf* depletion with this driver causes germ cell loss (Sênos Demarco et al., 2019), Vasa-positive germ cell number was used as a readout of rescue.

Rescue was assessed by co-expressing Fzo–EGFP–APEX2, human MFN1, or human MFN2. The chromosome II UAS-*Fzo–EGFP–APEX2* transgene was paired with a chromosome III *Marf*-RNAi transgene, whereas the chromosome III UAS-*MFN1* and UAS-*MFN2* transgenes were paired with a chromosome II *Marf*-RNAi transgene. Each crossing scheme included its own matched controls, and the Fzo and MFN1/MFN2 experiments were analyzed as separate cohorts. Flies carrying the two UAS transgenes were crossed to a *mito-roGFP; nos*-GAL4::VP16 line, in which *mito-roGFP* is on chromosome II and *nos*-GAL4::VP16 is on chromosome III. All crosses were performed at 25 °C. After eclosion, adult males were maintained at 29 °C for seven days before testis dissection.

For germ-cell analyses, each data point represented one testis from a different male; only one testis per male was included. Vasa-positive germ cells were counted per testis, and each testis was also scored for the presence or absence of Vasa-positive germ cells. The Fzo-rescue cohort included nine testes per genotype, and the MFN1/MFN2-rescue cohort included 15 testes per genotype; both cohorts were collected across three independent experiments. Human MFN2 expression and mitochondrial localization were evaluated by immunostaining testes expressing UAS-*MFN2* and matched controls.

### Immunofluorescence and microscopy

Testes were dissected on ice in phosphate-buffered saline (PBS) and fixed in 4% formaldehyde for 30 minutes at room temperature. Samples were rinsed once in PBS, washed three times for 10 minutes in 0.5% PBT (PBS containing 0.5% Triton X-100), and blocked for 30 minutes in PBS containing 3% bovine serum albumin, 0.1% Triton X-100, and 0.02% NaN₃. Samples were incubated overnight at 4 °C with primary antibodies diluted in blocking solution. Primary antibodies included mouse anti-Fas3 (7G10; 1:50; Developmental Studies Hybridoma Bank), rabbit anti-MFN2 (D2D10; 1:100; Cell Signaling Technology, #9482), rabbit anti-HA (C29F4; 1:100; Cell Signaling Technology, #3724), and rabbit anti-Vasa (1:50; Santa Cruz Biotechnology, #sc-30210). Samples were then washed, incubated for two hours at room temperature with species-appropriate Alexa Fluor 488-, 568-, or 647-conjugated secondary antibodies (1:500; Invitrogen), rinsed, and washed three times for 10 minutes in 0.5% PBT. Tissues were mounted in Vectashield containing DAPI (Vector Laboratories).

Images were acquired on a Zeiss LSM 980 laser-scanning confocal microscope using a 63× objective. Approximately 70 optical sections were collected per z-stack at a step interval of 1.5 µm. Image processing, area measurements, and pixel quantification were performed using ImageJ2 v2.14.0/ImageJ v1.54f (Rueden et al., 2017; Schneider et al., 2012). Mitochondrially targeted roGFP was used to visualize mitochondrial organization and nebenkern morphology. Nebenkern were segmented from confocal z-stacks using the Cellpose function (Stringer et al., 2021) in ZEISS arivis Pro v4.5.0, and their volume and surface area were measured from the resulting three-dimensional segments. Multiple nebenkern were measured from testes collected from three males per genotype, and each nebenkern was plotted individually and entered separately into the statistical comparisons. The same segmentation function was used to identify and count Vasa-positive germ cells per testis in the *Marf* knockdown and rescue experiments.

### Male fertility assays

Adult males of each genotype were maintained at 29 °C for 10 days after eclosion. For each genotype, five males were placed with 10 virgin w¹¹¹⁸ females at 25 °C. Parents were removed after three days, and offspring were counted nine days later. Each count was divided by five to calculate offspring per male. The *fzo* knockdown experiments included five independent biological replicates per genotype for chromosome III rescue transgenes and four for chromosome II rescue transgenes, each using a separate group of five males.

### Statistical analysis of genetic rescue experiments

Statistical analyses of the quantitative data in Fig. 7 were performed using GraphPad Prism v10.1.2. Two-tailed Student’s *t-*tests were used for comparisons of nebenkern volume and surface area (Fig. 7I–J), offspring per male (Supplementary Fig. S6B and E), and Vasa-positive germ cells per testis (Fig. 7C–D). The Fzo-rescue and MFN1/MFN2-rescue experiments were analyzed separately, using their respective matched controls. For fertility assays, each independent cross of five males was one replicate, and offspring counts were divided by five before analysis. Data are presented as mean ± SD where indicated; significance thresholds are specified in the figure legend.

### Declaration of generative AI and AI-assisted technologies in the manuscript preparation process

During the preparation of this manuscript, the authors used ChatGPT (OpenAI; GPT-6 Luna) to assist with language editing and revisions to improve clarity, readability, and organization. ChatGPT was used to draw animal symbols, which are shown in Figures 1B–C, 2A, and 3A–D, as well as *Drosophila* testis symbols shown in Figures 4H, 7A and 7G. Finally, ChatGPT assisted in producing the graphs of the selective pressure analysis shown in Fig 2C–D. All other components of the figures were drawn manually in PowerPoint and exported as PDFs. The authors reviewed and edited the resulting text and figures and take full responsibility for the content of the published article.

### Supplemental Material Summary

The supplemental material comprises six figures (Figs. S1–S6), five tables (Tables S1–S5), and three data files (Supplementary Data S1–S3). The figures provide expanded phylogenies and gene-copy distributions, expression analyses, sequence and structural comparisons, imaging, and complementation results. The tables document sequence and genome sampling, molecular-selection tests, drosophilid mitofusin loci, protein-structure comparisons, and fly stocks. Supplementary Data S1 provides the mitofusin protein sequences used in the comparative analyses; Supplementary Data S2 contains the broad phylogenetic analysis files, including alignments, trees, and supporting outputs; and Supplementary Data S3 provides the focused sequence alignments, tree inputs, and analysis outputs for the lineage-specific selection tests.

## DATA AVAILABILITY

The data supporting the findings of this study are available in the paper and its supplemental materials. The supplemental figures and tables, as well as the supplemental data, provide expanded phylogenetic trees and branch support, comparative genomic and locus-annotation data, selection-analysis results, expression analyses, and additional imaging and quantification supporting the complementation experiments. Accession numbers for publicly available sequence and transcriptomic datasets are provided in the manuscript or supplemental materials.

## ACKNOWLEDGMENTS

We thank Nathan Barney for initial efforts to characterize the role of Fzo in early germ cells and the *Drosophila* community for sharing protocols and reagents including: Thomas Rival for providing the *Marf^WT^* and *Marf^R364W^* transgenic fly lines; M. Van Doren, D. McKearin, and J. Chung for providing the *nos-GAL4::VP16*, *bam-GAL4:VP16*, and *UAS-Marf* lines, respectively; H. Sandoval and H. Bellen for providing the genomic *Marf–HA* line; and M. Fuller for providing the plasmid containing the *fzo* cDNA sequence. We also thank Daniel Promislow and Rishabh Kapoor for consultation on the phylogenetic and selective pressure analyses, and Jordan Kryza and Jery Joy for advice on the genetic experiments and technical assistance with confocal imaging. In addition, we sincerely thank members of the Jones, Nystul and Vaughen laboratories for insightful scientific discussions. This work was supported by the NIH (AG028092, AG040288, AG052732 to D.L.J.; F32GM167112-01 to HH) and a UCSF Bakar Aging Research Institute postdoctoral fellowship award to HH.

## AUTHOR CONTRIBUTIONS

H.H., R.D., and D.L.J. developed the concept and designed experiments; R.D. designed the Fzo-EGFP-APEX2 construct and performed the initial preliminary genetic experiments; H.H. performed the majority of the genetic experiments and ran all of the phylogenetic, synteny, selection and protein structure analysis; H.H. developed diagrams and schematics; H.H. and D.L.J wrote the manuscript; D.L.J supervised all aspects of this project. All authors had the opportunity to discuss results and comment on the manuscript.

---

**Supplementary Figure S1.**
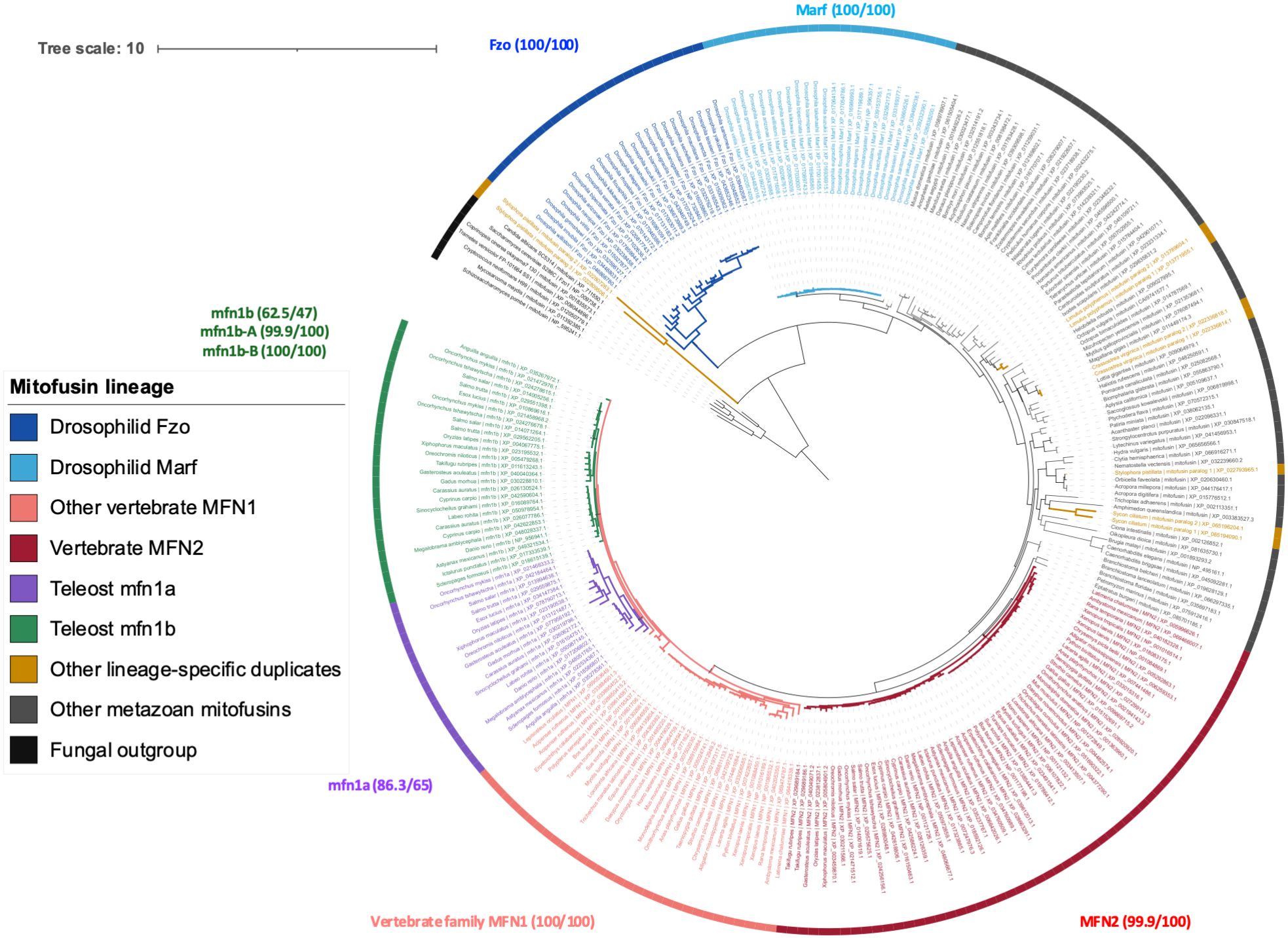
Expanded maximum-likelihood phylogeny of metazoan mitofusins. Maximum-likelihood phylogenetic analysis was performed using the curated 1,436-amino-acid alignment of 260 mitofusin proteins sampled from 143 metazoan species plus 7 fungal species selected as an outgroup. The tree was inferred in IQ-TREE v3.1.2 under the Q.INSECT+F+R8 substitution model and rooted using seven fungal mitofusin homologs. Branch support was evaluated with 1,000 SH-like approximate likelihood-ratio test replicates and 1,000 ultrafast bootstrap replicates; values shown for principal clades are reported as SH-aLRT/UFBoot. Branch and outer-ring colors identify drosophilid Fzo (dark blue), drosophilid Marf (light blue), other vertebrate MFN1 proteins (light red), vertebrate MFN2 (dark red), teleost mfn1a (purple), teleost mfn1b (green), other lineage-specific duplicates (gold), other metazoan mitofusins (gray), and the fungal outgroup (black). The teleost mfn1a and mfn1b lineages are nested within the vertebrate MFN1 family. Tip labels provide species, protein annotation, and accession number. The scale bar represents amino-acid substitutions per site.

**Supplementary Figure S2.**
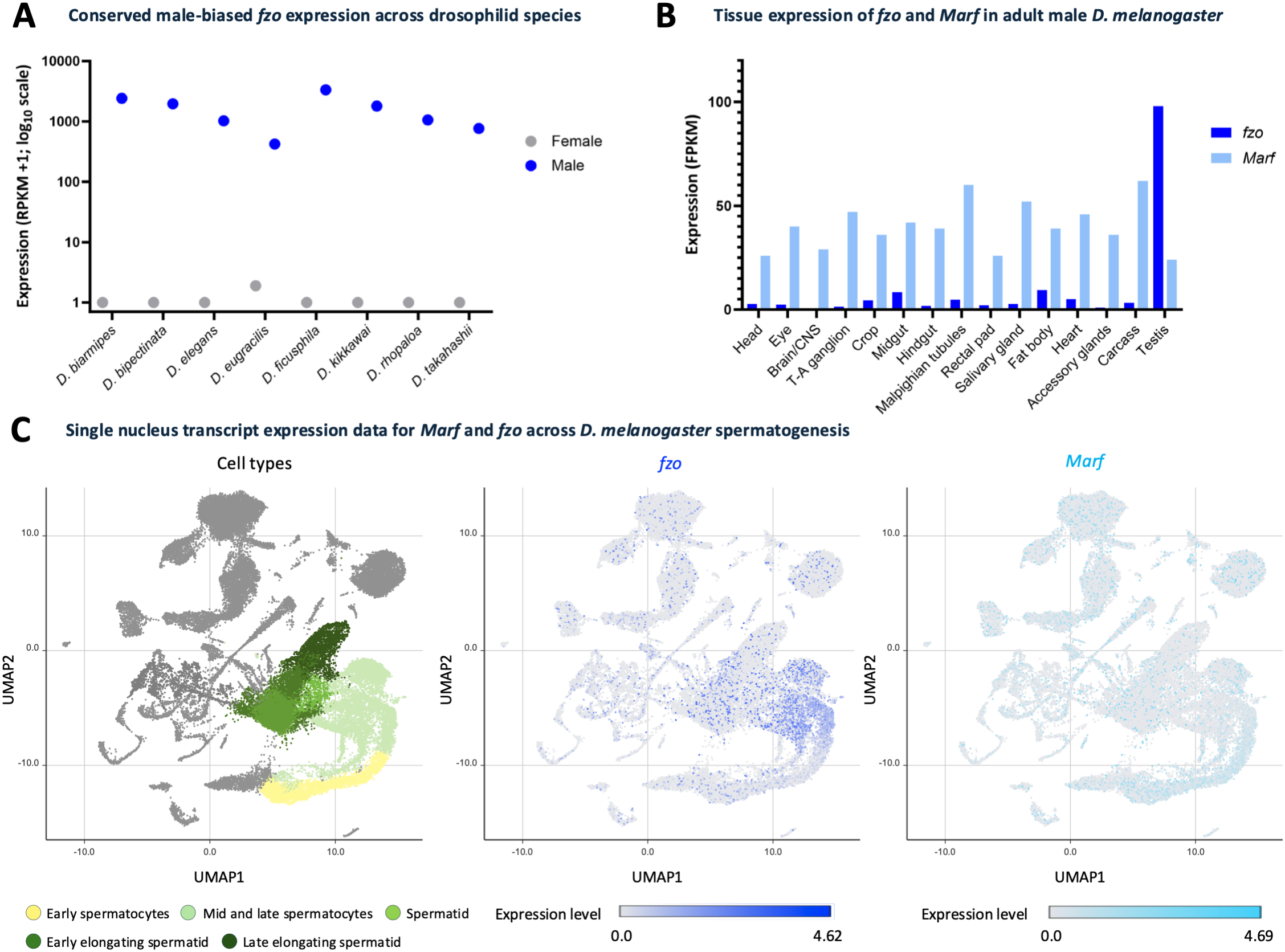
*fzo* exhibits conserved male-biased expression across drosophilids, testis-enriched expression in *Drosophila melanogaster*, and a distinct expression pattern during spermatogenesis. (A) Whole-adult expression of *fzo* in females and males from eight drosophilid species, obtained from publicly available RNA-seq data (GEO: GSE43321). Each point represents the reported RPKM value for one sex and species. For *D. ficusphila*, values represent the mean of two libraries; the remaining species were represented by one pooled library per sex. A pseudocount of 1 was added to each RPKM value to permit visualization on a log₁₀ scale. Strong male-biased *fzo* expression was observed across all eight species. (B) Gene-level RNA-seq expression of *fzo* and *Marf* across adult male *D. melanogaster* tissues. Bars show fragments per kilobase of transcript per million mapped reads (FPKM) reported by FlyAtlas 2. *Marf* was broadly expressed across the tissues examined, whereas *fzo* expression was strongly enriched in the testis. T–A ganglion, thoracicoabdominal ganglion. (C) UMAP visualization of single-nucleus RNA-seq data from adult *D. melanogaster* testes in the Fly Cell Atlas, accessed through ASAP ([FCA] Testis, 10x, Relaxed; ASAP24). Each point represents one nucleus, and identical UMAP coordinates are used for the cell-type annotation (left), *fzo* expression (middle), and *Marf* expression (right). Yellow denotes spermatocyte clusters 0–4, grouped as early spermatocytes. Light green denotes spermatocyte clusters 5–6 and 7a and the clusters annotated as spermatocyte, late primary spermatocyte, and maturing primary spermatocyte, grouped as mid and late spermatocytes. Medium green denotes the spermatid cluster. Early elongation-stage, early–mid elongation-stage, and mid–late elongation-stage spermatid clusters are displayed in darker shades of green, summarized in the figure key as early and late elongating spermatids. Remaining populations are shown in gray. Expression maps display values from the ASAP-normalized expression layer, with increasing blue (*fzo*) or cyan (*Marf*) intensity indicating higher expression values; the displayed ranges are indicated beneath each map.

**Supplementary Figure S3.**
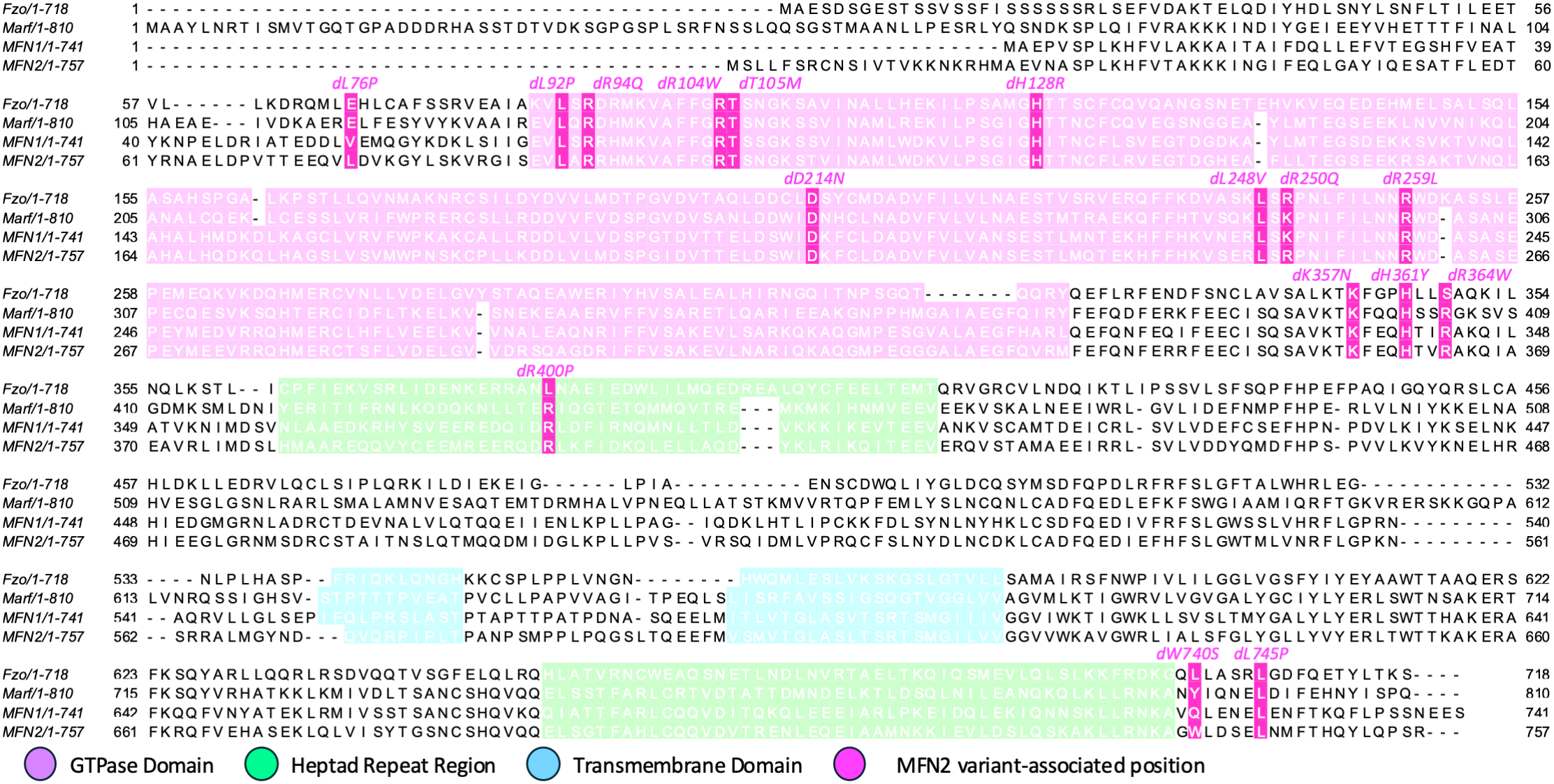
Fzo retains conserved residues at most examined CMT2A-associated sites despite extensive sequence divergence. Full-length multiple-sequence alignment of *Drosophila melanogaster* Fzo and Marf and human MFN1 and MFN2. Annotated GTPase, heptad-repeat, and transmembrane regions are shaded purple, green, and cyan, respectively. Positions corresponding to human MFN2 variants at 16 distinct positions reported in patients with Charcot–Marie–Tooth disease type 2A (CMT2A) and investigated in Marf by El Fissi et al. (2018) and Varuk et al. (2025 preprint) are highlighted in magenta. Labels use human MFN2 residue numbering, with the “d” prefix indicating corresponding substitutions modeled in Marf. Fzo retains the reference amino-acid state shared by Marf, MFN1, and MFN2 at most highlighted positions, including GTPase-domain sites where substitutions modeled in Marf impair mitochondrial fusion.

**Supplementary Figure S4.**
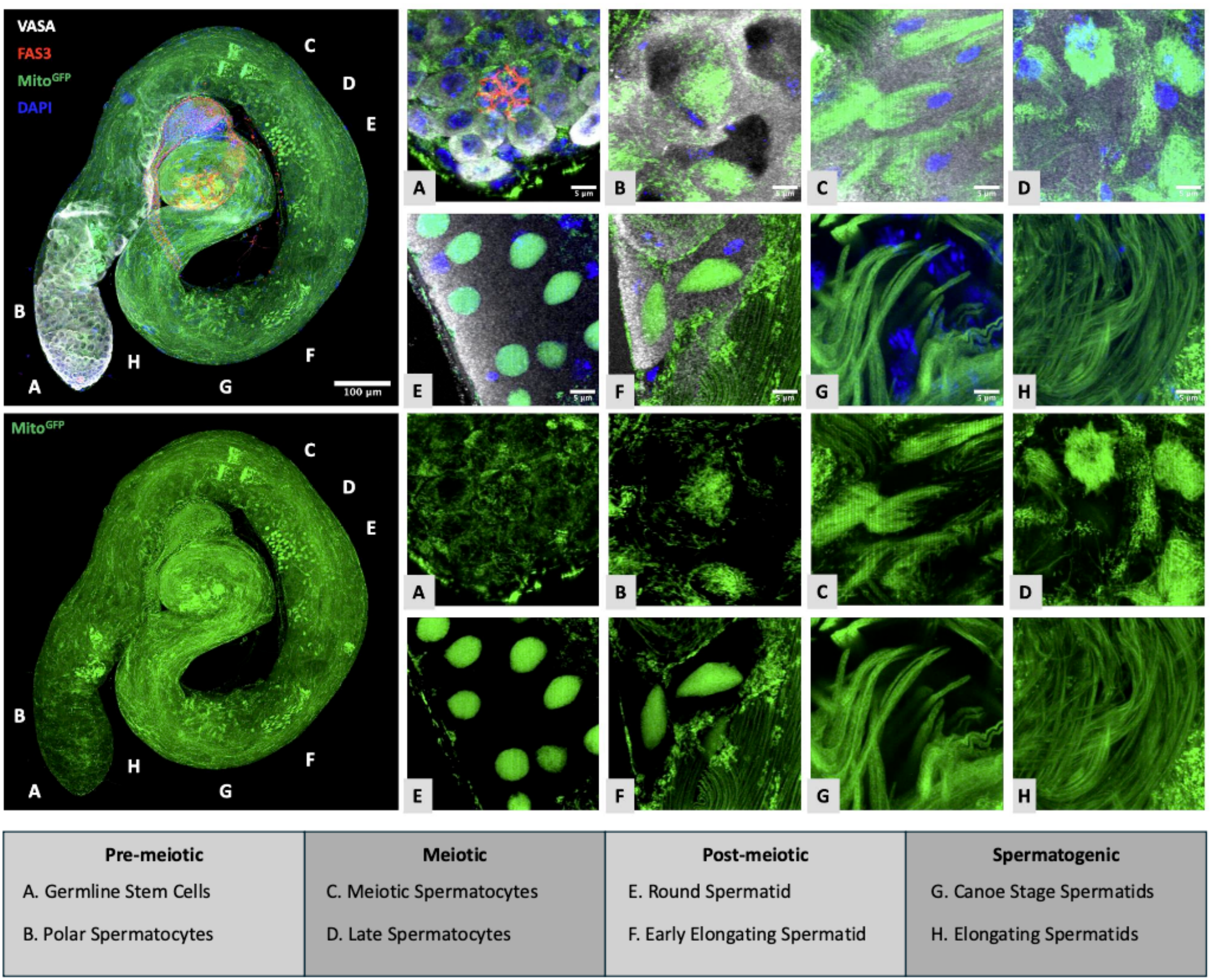
The *Drosophila* testis as a model system for studying mitochondrial dynamics. The *Drosophila* testis contains successive stages of germ cell differentiation, allowing mitochondrial remodeling to be examined throughout spermatogenesis. Left, whole-mount testis stained with Vasa (white) to label germ cells, Fas3 (red) to mark the hub and associated somatic structures, and DAPI (blue) to label nuclei. MitoGFP (green, lower panel) visualizes mitochondria. Regions corresponding to successive developmental stages are indicated (**A**–**H**). Right, representative higher-magnification images showing mitochondrial morphology at each stage. Mitochondria appear fragmented in germline stem cells (**A**) and become progressively elongated during spermatocyte development (**B**–**D**). Following meiosis, mitochondria undergo extensive fusion to form the spherical nebenkern in round spermatids (**E**). During spermatid elongation, the mitochondrial derivatives elongate along the developing sperm tail (**F**–**H**).

**Supplementary Figure S5.**
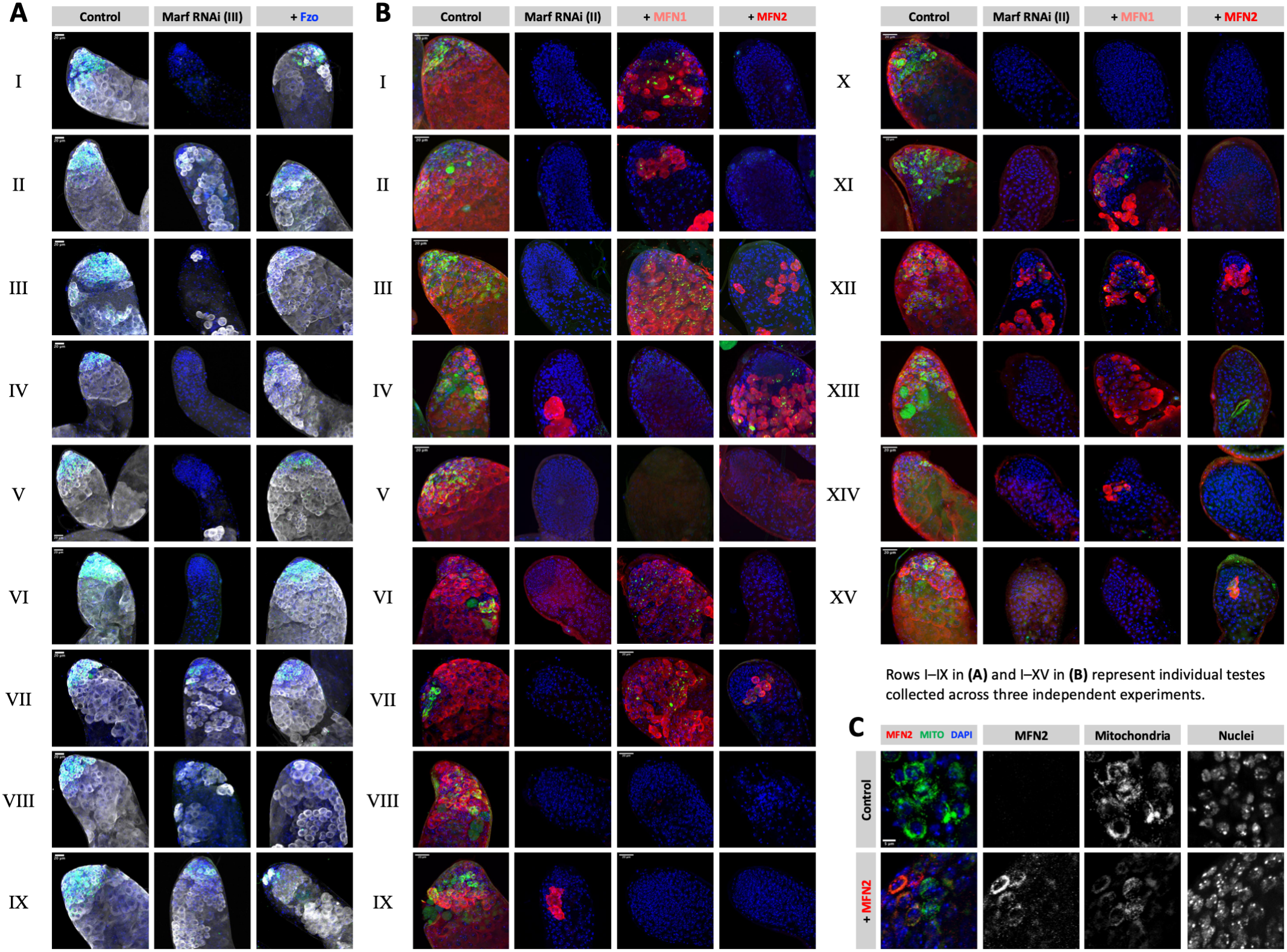
Complete imaging datasets for mitofusin rescue of early-germline defects caused by *Marf* depletion and validation of human MFN2 expression. **(A)** Confocal images of all testes included in the Fzo-rescue analyses shown in Fig. 7C and E. The experiment included nine testes per genotype. The Fzo–EGFP–APEX2 transgene, located on chromosome II, was tested using a *Marf*-RNAi transgene on chromosome III. **(B)** Confocal images of all testes included in the human MFN1/MFN2-rescue analyses shown in Fig. 7D and F. The experiment included 15 testes per genotype. The human MFN1 and MFN2 transgenes, located on chromosome III, were tested using a *Marf*-RNAi transgene on chromosome II. Rows I–IX in **(A)** and I–XV in **(B)** represent individual testes collected across three independent experiments. **(C)** Validation of human MFN2 expression and mitochondrial localization in the *Drosophila* germline. Testes expressing UAS-MFN2 and matched controls were stained for human MFN2 (red), mitochondria (green), and nuclei (blue). MFN2 signal was detected in the experimental genotype and substantially overlapped with mitochondria, confirming expression and mitochondrial targeting of the transgene. This control argues against complete absence of detectable MFN2 or gross mitochondrial mistargeting as explanations for the limited rescue. Scale bars, 20 μm in (**A–B**) and 5 μm in (**C**).

**Supplementary Figure S6.**
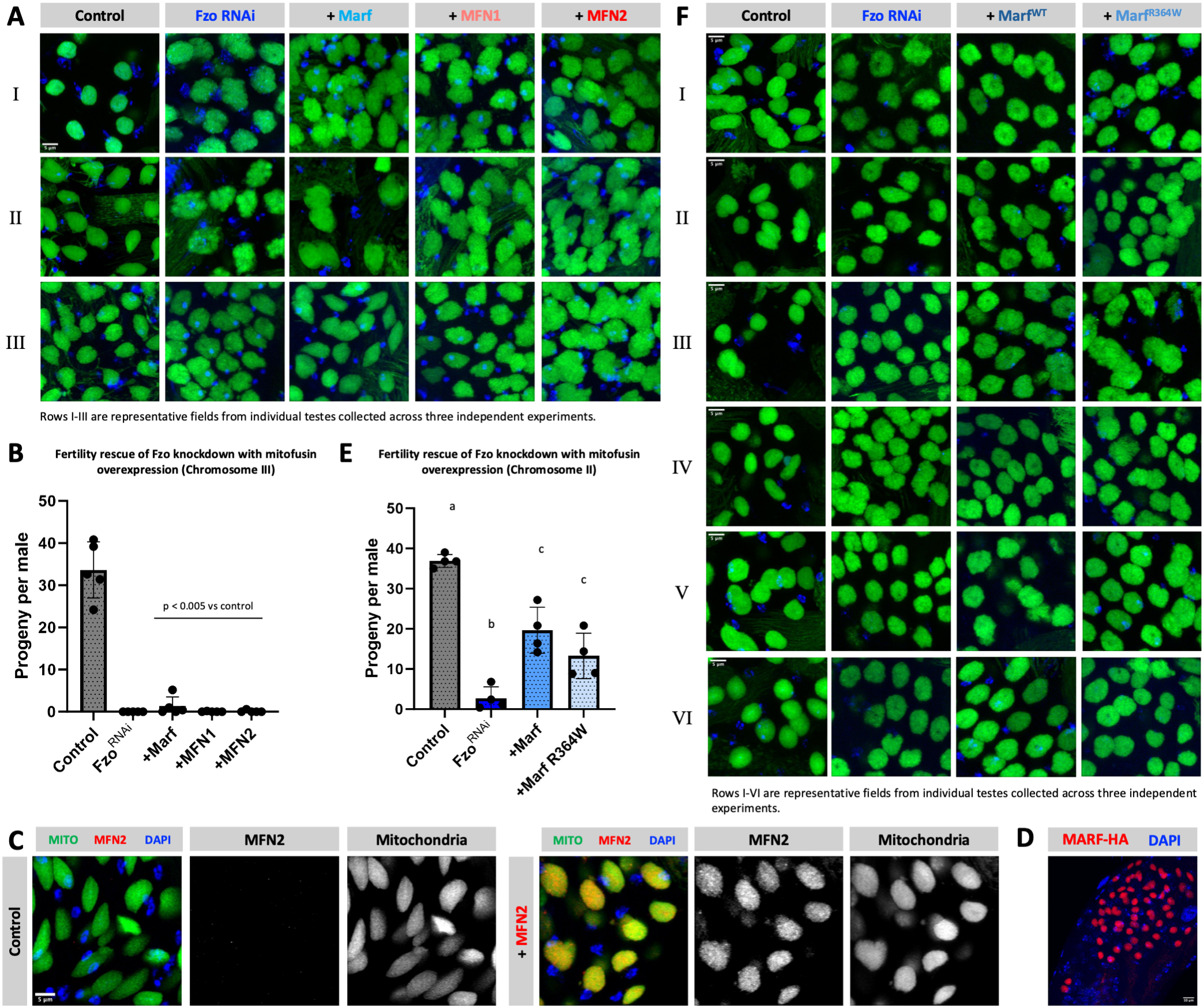
Mitochondrial morphology and fertility following *fzo* depletion and mitofusin complementation. **(A)** Complete imaging dataset of confocal images of spermatid nebenkerns from control testes and testes in which *fzo* was depleted in differentiating germ cells using *bam*-GAL4. Complementation was tested with chromosome III transgenes expressing *Drosophila* Marf, human MFN1, or human MFN2. Mitochondria are labeled with mitochondrial-localized GFP (green), and nuclei are stained with DAPI (blue). Rows I–III show representative fields from individual testes collected across three independent experiments. **(B)** Male-fertility assays following *fzo* depletion and complementation with chromosome III transgenes. Marf, MFN1, and MFN2 did not restore fertility. Data are from five independent experiments; each point represents the mean progeny per male in one experiment, and bars show mean ± SD. The indicated comparison with control was significant (p < 0.005). **(C)** Localization of human MFN2 in spermatids. Control testes and testes expressing human MFN2 were stained for mitochondria (green), MFN2 (red), and DNA (DAPI; blue). Individual MFN2 and mitochondrial channels are shown in grayscale. MFN2 signal overlapped with the mitochondrial nebenkern. **(D)** Localization of Marf–HA in testes carrying the separate genomic pCasper-*Marf*-HA transgene. Marf–HA was detected using an anti-HA antibody (red), and DNA was labeled with DAPI (blue); Marf–HA signal was detected at the nebenkern. **(E)** Male-fertility assays following *fzo* depletion and additional expression of wild-type Marf or Marf R364W from chromosome II transgenes. Both constructs increased progeny production relative to *fzo*-RNAi alone but did not restore fertility to control levels. Endogenous Marf was present. Each point represents the mean progeny per male in one of four independent experiments, and bars show mean ± SD. Different letters indicate statistically significant differences by pairwise t-tests (p < 0.05). **(F)** Complete imaging dataset of images from the chromosome II cohort, showing control testes, testes expressing *fzo*-RNAi, and testes expressing *fzo*-RNAi together with wild-type Marf or Marf^R364W^. Rows I–VI show representative fields from individual testes collected across three independent experiments. Mitochondria are labeled with mitochondrial-localized GFP (green), and nuclei are stained with DAPI (blue). Scale bars, 5 μm in **(A)**, **(C)**, and **(F)**, and 10 μm in **(D).**

## ABBREVIATIONS

1R: first round of vertebrate whole-genome duplication
2R: second round of vertebrate whole-genome duplication
3R: teleost-specific third round of whole-genome duplication
aBSREL: adaptive branch-site random effects likelihood
APEX2: engineered ascorbate peroxidase 2
CMT2A: Charcot–Marie–Tooth disease type 2A
HR1: heptad repeat 1
HR2: heptad repeat 2
LRT: likelihood-ratio test
NCBI: National Center for Biotechnology Information
RPKM: reads per kilobase of transcript per million mapped reads
RU486: mifepristone
SH-aLRT: SH-like approximate likelihood-ratio test
UAS: upstream activating sequence
VP16: herpes simplex virus protein 16 transactivation domain

